# Circadian and infradian patterns in continuous three-month actimetry recordings and psychological tests of adrenal insufficiency patients and controls

**DOI:** 10.64898/2026.11.30.770115

**Authors:** Lakshmi Kalathinkunnath, Jozsef Arato, Hannes Beiglböck, Michael Krebs, Guadalupe Rodríguez-Ferrante, Peter Wolf, Helmut Leder, Kristin Tessmar-Raible

## Abstract

Humans are exposed to environmental and societal rhythms of various period lengths. Whereas the importance of circadian timing for human physiology and behavior is undoubted, its interaction with rhythms of other periods is far less understood. Furthermore, systematic insights into the effects of endocrinological diseases and their treatments on human chronobiology are rare.

To gain further insight into human chronobiology and its alterations, we analyzed circadian and infradian rhythms in 22 patients with Addison’s disease (primary adrenal insufficiency) undergoing glucocorticoid replacement therapy, along with 40 control subjects of comparable age and sex. Over a three-month period, we assessed chronotype and sleep parameters using self-reports and actimetry, along with five repeatedly-performed psychology-based tests.

Control individuals exhibited a cluster of significant periodicities between 26d-31d in their main sleep duration. These monthly/lunar periods were detected in more control individuals than the 7-day period that aligns with the societal weekly rhythm. (Semi)monthly periods were also present in sleep onset times of controls, again more frequently than the 7d period. These infradian patterns differed in patients. Given the co-detection of several infradian periods, we tested how these could influence each other in a wave interference model, including 7d, 27.55d and 29.5d periods. A simulation over >400d revealed that individual infradian periods can vanish below statistical detection for parts of the interference cycle, possibly explaining discrepancies between already existing studies.

Finally, patients exhibited on average earlier chronotypes compared to controls. Psychology-based task performances of patients vs. controls revealed that three of our five tests are sensitive to chronotype, time of day and lunar month.

Our results show that primary adrenal insufficiency with glucocorticoid replacement therapy is associated with effects on sleep and cognitive parameters. Besides diel parameters, our analyses reveal that monthly/lunar time can be a relevant variable for human sleep and cognition.

## Introduction

Secretion of glucocorticoids from the adrenal glands is essential for life and temporally highly regulated ^1,2^. They exhibit both circadian (diel) ^1^ and ultradian components ^3^ that modulate sleep behavior, working memory and emotional processing in humans ^3–6^. Specifically, the daily rhythm of cortisol, the main human glucocorticoid, rises during sleep, peaks in the morning (shortly before activity starts) and declines towards the evening. Glucocorticoids are entrainment signals for peripheral clocks ^6–9^. In turn, the daily fluctuations in levels of glucocorticoids depend on the expression of core circadian clock genes in the suprachiasmatic nucleus (SCN) that directly impact on the hypothalamic-pituitary-adrenal (HPA) axis via the regulation of ACTH secretion ^6,10^.

Failure of glucocorticoid synthesis and secretion by the adrenal glands results in adrenal insufficiency ^11^. Patients diagnosed with adrenal insufficiency require daily glucocorticoid replacement therapy, the dosage of which should ideally mimic the endogenous secretion. The current glucocorticoid replacement therapy does not replicate physiological, ultradian pulses of the hormone, which might have psychopathological and cardiovascular effects ^3^. Major fluctuations in cortisol levels from immediate release formulations likely cause disruption of peripheral circadian clocks ^6,7,1^. Behavioural alterations have been observed in infants when synthetic glucocorticoids were injected out of circadian phase in mothers with risk of preterm delivery^12^. Despite the indications that connect biological time, glucocorticoid release, behavior and physiology, the relationship between glucocorticoid therapy and chronobiological parameters is only scarcely studied in patients with adrenal insufficiency. Therefore, analyzing possible variations in the chronobiological profile of adrenal insufficiency patients undergoing treatment in comparison to a healthy cohort will be a step towards better understanding the disease, its diagnosis and treatment. In addition, this might also provide novel insights into the chronobiology of healthy individuals.

Notably, when attempting such studies, it is relevant to consider that human circadian timing varies amongst individuals ^13,14^, which can be assessed by determining their respective chronotypes. Chronotype is basically a measure of how individuals with differing endogenous timing entrain to the same cyclic environment. The individual chronotype pertains to the entire physiology, such as rhythms in blood pressure, body temperature, enzymatic activities or the sleep/wake times ^15^. Chronotypes are defined by genetics, age and biological sex ^13,15–18^. They have been reported to influence cognitive parameters. Enhanced performances in tasks that measured attention and memory have been observed for individuals when they are in their circadian-preferred compared to non-preferred time ^19–21^. We wondered whether and to which extent chronotype distribution and cognitive task performance with reference to biological timing, along with measurable rhythms such as that of sleep patterns, may be altered in adrenal insufficiency patients under glucocorticoid replacement therapy. We also investigated the impact of timing on less explored aspects of psychology, like emotion recognition, aesthetic sensitivity and implicit cognition.

Besides daily rhythms, a second temporal cycle that has recently received increasing attention is the lunar/monthly cycle ^22–24^. Lunar-controlled biology-at first glance often critically eyed as almost pseudoscientific when mentioned in the context of human biology-may appear less strange when considering the human position in the animal phylogenetic tree, as lunar (semi)monthly timing is phylogenetically wide-spread and even present in the close relatives of humans, such as monkeys and great apes ^25–30^. As increasing evidence is mounting on effects of lunar monthly cycles on sleep and behaviour in humans ^31–35^, we considered this a potential variable we should not be blind for in our study.

Thus, to better understand the interconnection between glucocorticoids, chronobiology and psychological performance, we assessed patients diagnosed with primary adrenal insufficiency under stable, conventional hydrocortisone replacement therapy versus healthy controls for sleep timing and general chronobiological parameters via the more subjective Munich Chronotype questionnaire, as well as parallel actimetry measurements. To gain insights into the effects these conditions have on various cognitive and emotional abilities, this was combined with psychological tests at specific daily and lunar monthly timepoints.

## Results

### Analyses on the daily time scale

Our geographically coherent cohort consisted of 22 patients diagnosed with autoimmune adrenalitis, resulting in primary adrenal insufficiency (Addison’s disease), treated with stable hydrocortisone replacement therapy (wherein the drug is only administered during daytime) and 40 healthy individuals. All individuals analysed live predominantly in the Vienna area. We assayed more control than patient individuals, but both populations were matched for age (53.77±17.27 vs 47.77±14.94 years) and biological sex (15f/7m vs 31f/9m).

Patients and controls were continuously monitored by actimetry for their activity-rest patterns over three months (ActTrust2, Condor Instruments Ltda, SP, Brazil; **Fig.1A**). Over the course of the three-months trial, all participants completed online four sets of identical, but order-randomized psychology-based tasks (**Fig.1A**, **Table 1**), as well as the Munich Chronotype Questionnaire (MCTQ, ref. ^13^). The tasks tested attention (Psychomotor Vigilance Task), aesthetic sensitivity (Visual Aesthetic Sensitivity Test), emotion recognition and social sensitivity (Reading the Mind in the Eyes Test), implicit association of concepts (Implicit Association Test) and face matching (Glasgow Face Matching Test) (**Fig.1B**). Chronotypes can be assessed by monitoring the start and end of sleep on days with and without temporal restrictions like an alarm clock, and deriving a variable called mid-sleep ^13^; a method, which we used both for the MCTQ and actimetry. First, the chronotypes of all participants based on their MCTQ reports were determined.

**Figure 1.**
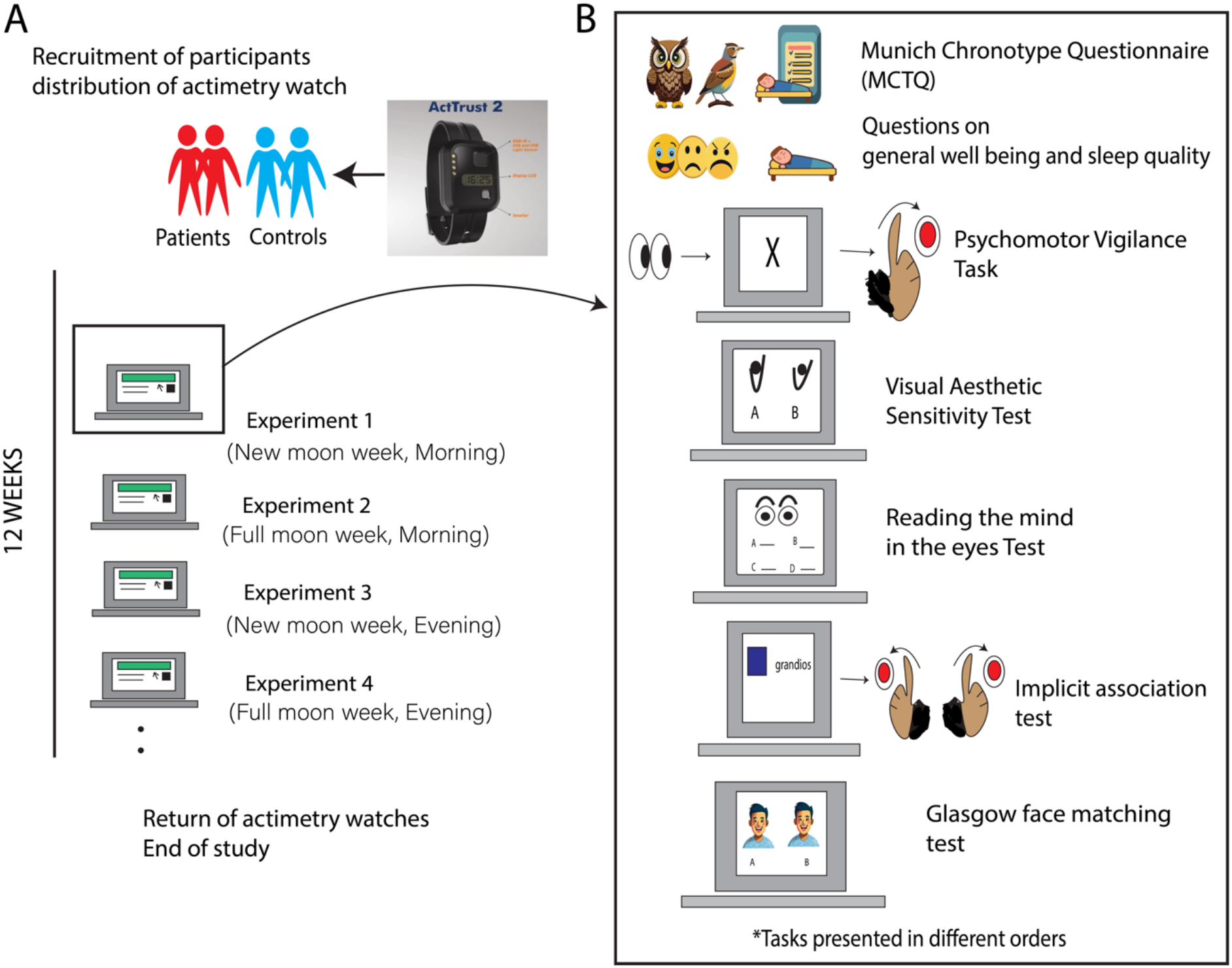
Outline of the study. A) Patient and control cohorts received actimetry devices and repeatedly performed the B) outlined questionnaires and psychological tasks.

**Table 1:** Schedule of online experiments: Each participant was notified of the experiment via email, and took part in the experiment remotely. The link was open only for the mentioned time intervals each day.

| **Days** | **Time frame** |
|---|---|
| September 19 – October 3, 2022 | Morning (5:00 – 9:00) |
| October 8 – October 15, 2022 | Morning (5:00 – 9:00) |
| October 22 – October 29, 2022 | Evening (18:00 – 22:00) |
| November 4 – November 12, 2022 | Evening (18:00 – 22:00) |
| November 18 – November 26, 2022 | Evening (18:00 – 22:00) |
| December 2 – December 10, 2022 | Morning (5:00 – 9:00) |

Chronotype distribution was not influenced by the time of day or day of the month on which the questionnaires were completed (**Fig. 2A-B, SuppFig.S1A-D**), nor by the chronological order of the experiments (F**ig. 2C****, SuppFig.S1E-F**). We next estimated the median chronotype value by combining the four measurements for each participant. This revealed that the patient population was significantly earlier than the controls (Mann-Whitney U test (U=227, p=0.041), **Fig.2D**), which is also visible in the chronotype distribution (Kolmogorov-Smirnov test, D=0.44, p= 0.017, **Fig.2E**).

**Figure 2.**
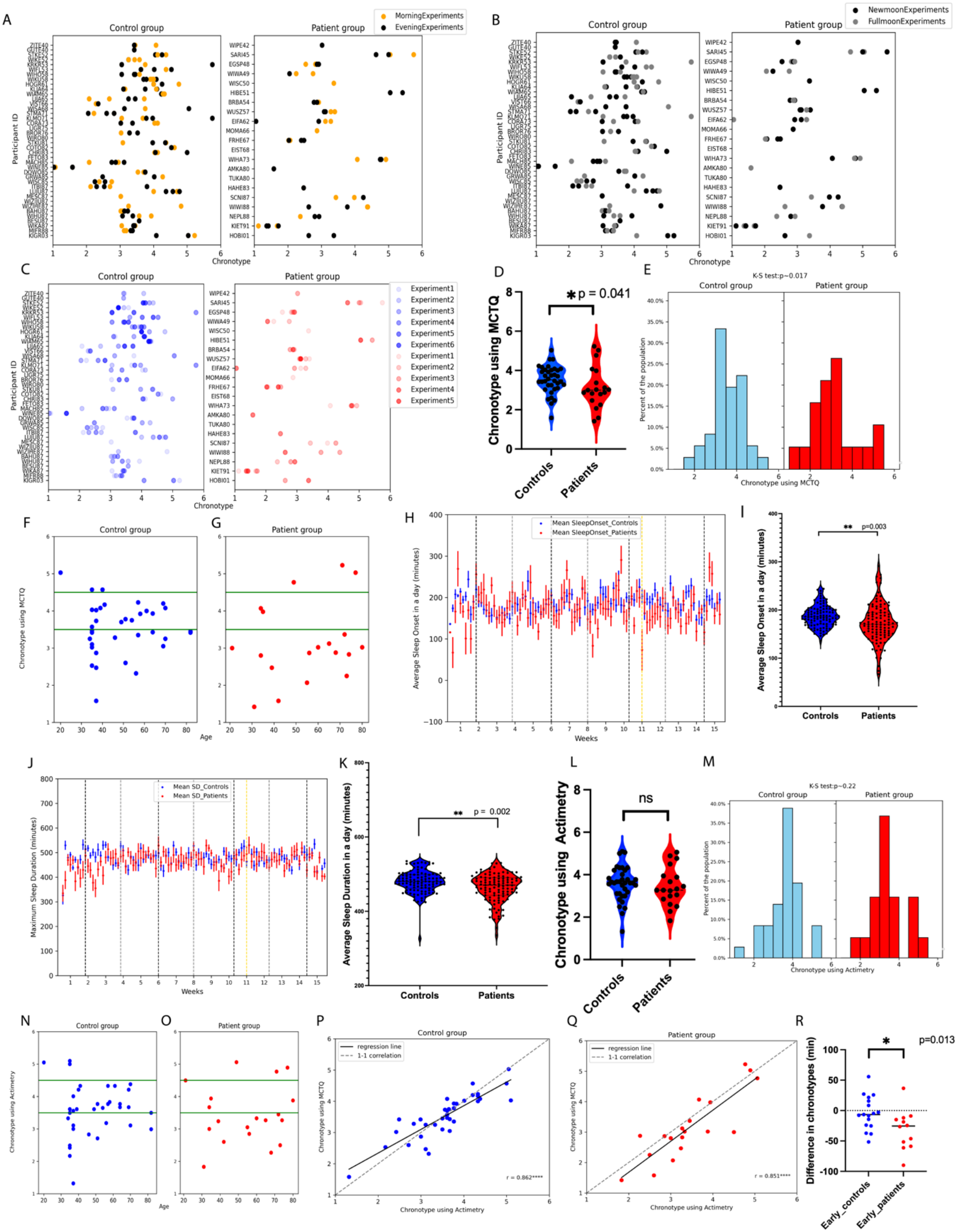
**MCTQ- and actimetry-based analyses reveal earliness in sleep-patterns in patients compared to controls**. **A)** Chronotype distribution shows no difference with respect to time of day of the online experiment. yellow: morning sessions, black: evening sessions **B)** No difference is observed in chronotype distribution when lunar time is considered. grey: week around full moon, black: week around new moon **C)** Chronotype distribution with respect to chronological order of the online experiment exhibits no differences. Entries calculated for each successive experiment are presented in a darker shade than the preceding one. See **SuppFig.S1** for statistical *analyses of A-C. **D**)* Violin plots of chronotypes (median value, MCTQ entries) are significantly different between the two cohorts (Mann-Whitney U test (U=227, p=0.041)) **E)** Histogram of chronotypes (MCTQ entries).(Kolmogorov-Smirnov test between both cohorts: D=0.44,p=0.017). **F,G**) Distribution of chronotypes (median value, MCTQ entries) depicted with increasing age, and segregated into early (1-3.5), intermediate (3.5-4.5) and late (>4.5) demarcated by a green line. **H**) Distribution of average sleep onset for all participants in a cohort for each day, calculated as minutes after local sunset. Black lines:newmoon, grey lines:fullmoon; yellow line represents change in DST. **I**) Average sleep onset (in minutes after local sunset) for all participants in a cohort for each day shows earlier onset times for patients than controls (one-way ANOVA, F(1,103)=3.29,p=0.003). **J**) Distribution of the average duration of the longest sleep episode (maximum sleep duration) for all participants in a cohort for each day. Black lines:newmoon, grey lines:fullmoon; yellow line represents change in DST. **K**) Average maximum sleep duration for all participants in a cohort for each day shows lower sleep duration for patients than controls (one-way ANOVA, F(1,103)=9.87,p=0.002). **L**) Violin plots of chronotypes (Actimetry measurement): no difference between cohorts (Mann-Whitney U test (U=296, p=0.421)) **M**) Histogram depicting chronotype based on actimetry readings. (Kolmogorov-Smirnov test: D=0.3,p=0.22) **N,O**) Distribution of chronotypes based on actimetry sorted by increasing age, and chronotypes segregated into early (1-3.5), intermediate (3.5-4.5) and late (>4.5) demarcated by a green line. **P,Q**) Correlation plots for chronotypes calculated using MCTQ and Actimetry for controls and patients respectively. **R**) Significant differences between self-reported and actimetry-based chronotypes from controls and patients of the early chronotype (Mann-Whitney U test, U=46.50, p=0.013). controls: blue, patients: red.

For detailed subsequent analyses, we segregated chronotypes into early (1-3.5), intermediate (3.5-4.5) and late (>4.5) (participant population belonged to the same geographic location, and chronotype segregations as in ref. ^17^). We noticed that especially the patient population showed an increased tendency towards being an early chronotype with increased age (**Fig.2G, SuppFig. S1H,J),** a tendency also seen in general human populations ^36^ and less prominent in our control subjects (**Fig.2F, SuppFig.S1G,I)**. In agreement with the MCTQ-based chronotype calculations, the comparison between cohorts for the daily average sleep parameters (duration of the longest sleep episode and associated sleep onset) derived from actimetry showed earlier sleep onset in patients (one-way ANOVA, F(1,103)=3.29,p=0.003, **Fig 2H,I**). It also showed an on average shorter sleep duration for the patient population in comparison to the controls (one-way ANOVA, F(1,103)=9.87,p=0.002, **Fig 2J,K**).

We also performed a linear mixed model analyses of the unaveraged data to investigate the temporal aspect in more detail. While the overall trendline over time still shows earlier sleep onset and shorter sleep duration in patients (**SuppFig.S2A-D**), this varies significantly over time (**Fig. 2H,J, SuppFig.S2A-D**), reflected in no significance in the linear mixed model when tested over the entire duration (**Tables 2 and 3**). We interpret the data such that at specific times (and in the overall average), patients show an earlier sleep onset and shorter sleep duration than controls, while at other times this relationship is reversed. This may be connected to the differing infradian periods detected in controls vs. patients (see section on infradian periods below). Notably, the linear mixed model analyses revealed a slight increase in sleep onset around 0.65 units per day (p<0.001) for both cohorts (**Table 2, SuppFig. S2**), as reported in the literature for the winter season ^37,38^. Sleep duration for both cohorts showed a small overall decrease (-0.13 units per day) across all monitored days (**Table 3, SuppFig. S2**). This differs from reports on winter months ^39^ and may reflect the fact that the data were recorded in the autumn transition period (including the change in daylight saving time) or an influence of varied routines at the end of the COVID pandemic period.

**Table 2:**
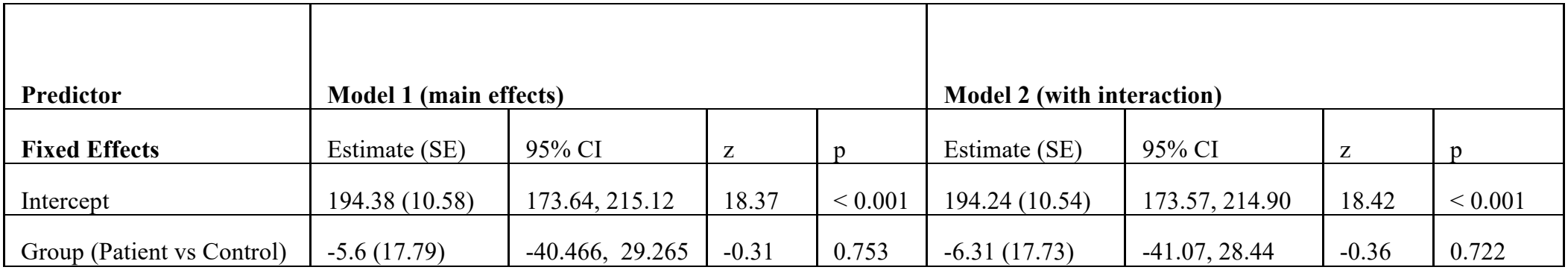
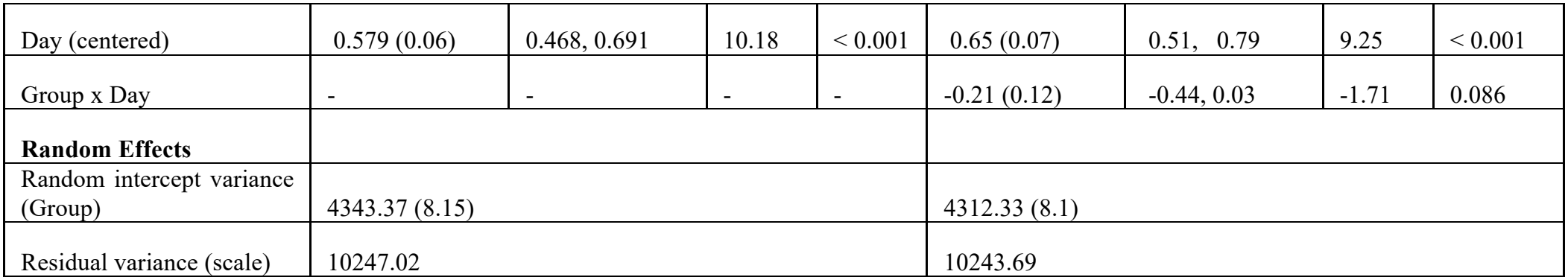
Linear mixed model results for sleep onset.

**Table 3:** Linear mixed model results for sleep duration.

| **Predictor** | **Model 1 (main effects)** |  |  |  | **Model 2 (with interaction)** |  |  |  |
| **Fixed Effects** | Estimate (SE) | 95% CI | z | p | Estimate (SE) | 95% CI | z | p |
|---|---|---|---|---|---|---|---|---|
| Intercept | 481.26 (10.21) | 461.25, 501.27 | 47.14 | < 0.001 | 481.21 (10.23) | 461.17,501.25 | 47.05 | < 0.001 |
| Group (Patient vs Control) | -13.92 (17.17) | -47.57 ,19.72 | -0.81 | 0.417 | -14.18(17.2) | -47.90, 19.54 | -0.82 | 0.41 |
| Day (centered) | -0.129 (0.06) | -0.25, -0.01 | -2.077 | 0.038 | -0.10 (0.08) | -0.25, 0.05 | -1.34 | 0.18 |
| Group x Day | - | - | - | - | -0.08 (0.13) | -0.33,0.18 | -0.59 | 0.56 |
| **Random Effects** |  |  |  |  |  |  |  |  |
| Random intercept variance (Group) | 4007.90 (6.94) |  |  |  | 4022.18(6.97) |  |  |  |
| Residual variance (scale) | 12368.97 |  |  |  | 12370.17 |  |  |  |

Although on average an earlier sleep onset is present in the actimetry data, consistent with the MCTQ chronotype results, comparison between cohorts for the chronotypes derived from actimetry showed no significant difference (Mann-Whitney U test (U=296, p=0.421, **Fig.2L**). This is consistent with the mixed model analysis, as it reflects the fact that for the actimetry-based chronotype analyses all timepoints over the continuous three months period are taken into account, while the MCTQ is restricted to those 4 timepoints when the questionnaires were performed. Upon examining the chronotypes, we noticed that patients generally had earlier chronotypes in the MCTQ, compared to their actimetry-based chronotype (**Fig.2Gvs.O, Fig.2Q**:shifted regression line, **Fig.2R**). This effect was not generally visible in the controls (**Fig.2Fvs.N,2P**). The MCTQ may thus reflects the perception of the participants at the specific timepoints when the tests were performed.

### Analyses on infradian time scales (weekly, monthly)

Given the increasing reports on infradian, particularly (semi)lunar, periods in data of human and non-human primates ^22–25,31–35^, we next analyzed the longest sleep episode (maximum sleep duration) and associated sleep onsets over the three-months trial for possible infradian (longer than a day) rhythmicities by best fitting of cosine waves (within the period range 7d-40d staggered by 1d, see methods for details).

Given the prominence of the weekly schedule in Western societies (like Austria), and several reports of its effects on sleep ^39–41^, we expected a seven-day period to be among the most prominent in the healthy population, and possible changes of this in the patients. While the seven-day period is indeed a statistically significant period in the averaged datasets for sleep onset and duration of controls (**Fig.3A-D, Table 4)**, it was only significantly present in 10 control participants for sleep duration (**SuppTable 1)** and 7 control participants for sleep onset (**SuppTable 2).**

**Figure 3.**
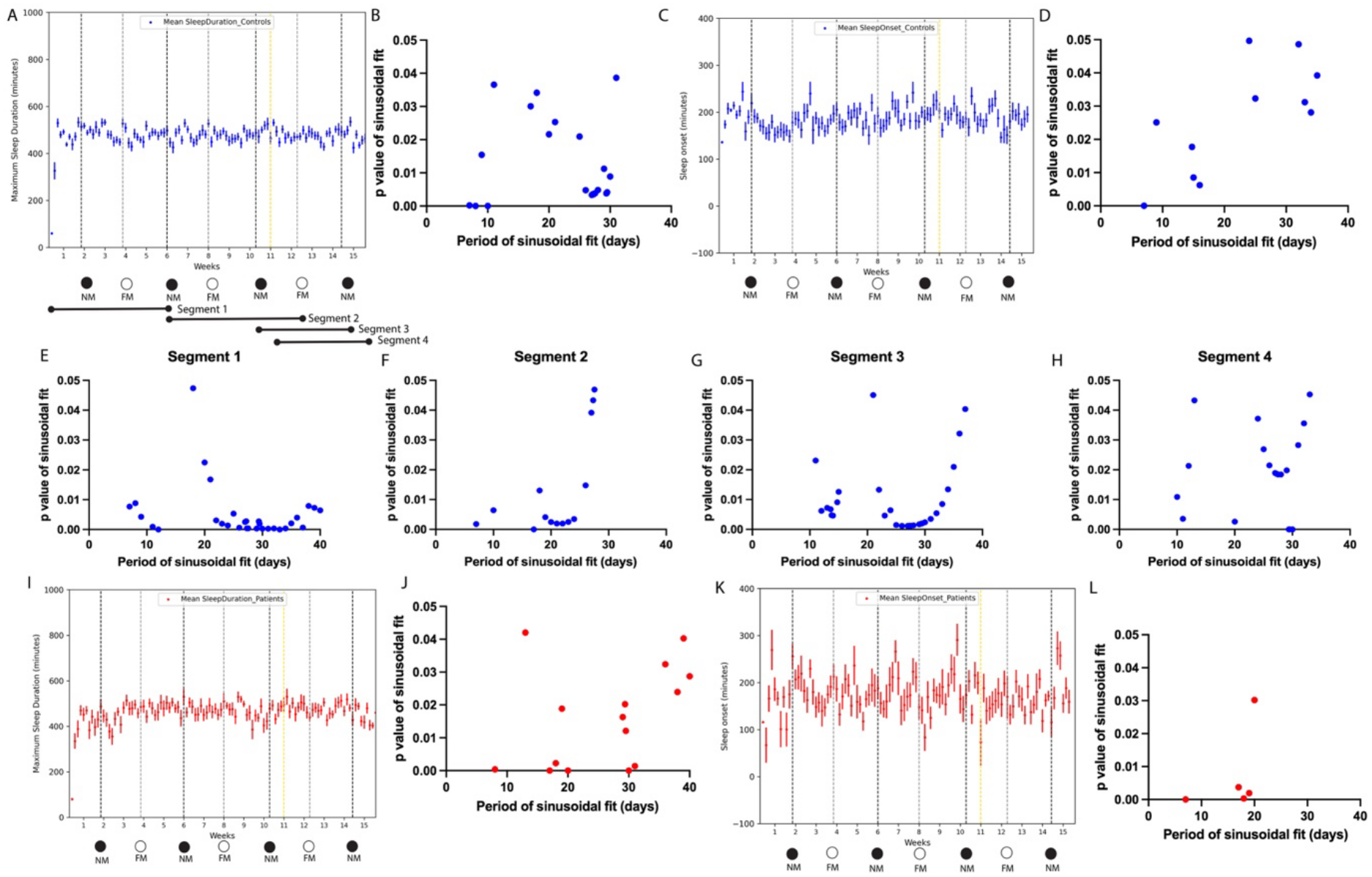
Analyses of periodicities in sleep parameters. **A)** control population: distribution of the average sleep duration for each day **B**) control population: p-values of all significant cosine fits (p<0.05) for the daily maximum sleep duration episode plotted relative to their periods. **C)** control population: distribution of the average sleep onset of the respective major sleep episodes of each day. **D)** control population: p-values of all significant cosine fits (p<0.05) for sleep onset (of the maximum sleep duration) plotted against their periods. **E-H**) control populations: p-values of all significant cosine fits (p<0.05) for the daily major sleep episodes (maximum sleep duration) plotted against their periods for **E)** segment 1, **F**) segment 2, **G)** segment 3 and **H)** segment 4. **I,J)** patient population: distribution of the average sleep duration for each day and respective p-values of all significant cosine fits (p<0.05) plotted relative to their periods. **K,L)** patient population: distribution of the average sleep onset of the respective major sleep episodes of each day and respective p-values of all significant cosine fits (p<0.05) plotted against their periods. moon phases: NM: new moon, FM: full moon

**Table 4:** Periodicity of sleep parameters: For each cohort dataset, periodicity for various periods (days) with respect to the start date of data collection were checked using GLMM cosinor analysis (^76^). The p values here represent the statistical significance of the amplitude of the sinusoidal fit, which confirms that the rhythmic variation in the data is not due to random chance and that there is an oscillatory pattern present. Significant p values are marked in yellow. SD represents the maximum sleep duration, and SO represents sleep onset.

| **Frequency (days)** | **Control population- p values of sinusoidal fit** |  | **Patient population - p values of sinusoidal fit** |  |
|  | SO | SD | SO | SD |
|---|---|---|---|---|
| 7 | 2.518e-07 | 0.00017024 | 6.1041e-10 | 0.2214007 |
| 8 | 0.0694214 | 6.0469e-12 | 0.219944 | 0.0003793 |
| 9 | 0.025101 | 0.01543 | 0.2087941 | 0.73172 |
| 10 | 0.24854 | 2.4106e-07 | 0.2443005 | 0.41421 |
| 11 | 0.18238 | 0.036559 | 0.12519 | 0.11722 |
| 12 | 0.56787 | 0.23815 | 0.48229 | 0.11584 |
| 13 | 0.46185 | 0.14796 | 0.10513 | 0.04201 |
| 14 | 0.27935 | 0.061338 | 0.16818 | 0.2004151 |
| 15 | 0.0085065 | 0.18662 | 0.20638 | 0.16767536 |
| 16 | 0.0062385 | NaN | 0.22875 | 0.3725916 |
| 17 | 0.16202 | 0.030083 | 0.0037305 | 3.8853e-07 |
| 18 | 0.2385752 | 0.034126 | 0.00032186 | 0.0022636 |
| 19 | 0.051701 | 0.061955 | 0.0019551 | 0.018845 |
| 20 | 0.055058 | 0.0215914 | 0.030167 | 1.2904e-08 |
| 21 | 0.21626 | 0.025331 | 0.16739 | 0.459261 |
| 22 | 0.92236 | 0.10853 | 0.32107 | 0.2515438 |
| 23 | 0.2196642 | 0.2488173 | 0.33301 | 0.150013 |
| 24 | 0.049628 | 0.21688 | 0.27586 | NaN |
| 25 | 0.0323076 | 0.020928 | 0.132727 | 0.2222 |
| 26 | 0.061102 | 0.0047883 | 0.081599 | 0.22155 |
| 27 | 0.21769 | 0.0033417 | 0.063527 | 0.29656 |
| 28 | 0.56062 | 0.0048139 | 0.057456 | 0.29293 |
| 29 | 0.59468 | 0.011211 | 0.089092 | 0.01632 |
| 30 | 0.26703 | 0.0088804 | 0.1272277 | 1.2887e-07 |
| 31 | 0.10603 | 0.038634 | 0.214555 | 0.0014073 |
| 32 | 0.048593 | 0.1761288 | 0.35435 | 0.19861 |
| 33 | 0.031192 | 0.273218 | 0.79135 | 0.14651 |
| 34 | 0.028105 | 0.61272 | 0.59694 | 0.096508 |
| 35 | 0.039218 | 0.68616 | 0.55601 | 0.070973 |
| 36 | 0.078346 | 0.50693 | 0.48368 | 0.032413 |
| 37 | 0.16381 | 0.373414 | 0.418866 | 0.058338 |
| 38 | 0.30125 | 0.266533 | 0.3424228 | 0.023938 |
| 39 | 0.46908 | 0.2077035 | 0.28155788 | 0.040289 |
| 40 | 0.511451 | 0.1753979 | 0.2353647 | 0.028742 |
| 13.6 | 0.71819 | 0.067644 | 0.24488 | 0.2427675 |
| 13.78 | 0.49011 | 0.0585945 | 0.21369 | 0.2563334 |
| 14.77 | 0.017735 | 0.14306 | 0.14589 | 0.10969 |
| 27.21 | 0.27293 | 0.003576 | 0.060043 | 0.29794 |
| 27.32 | 0.3071 | 0.0035617 | 0.058454 | 0.23308 |
| 27.55 | 0.38934 | 0.0038552 | 0.055647 | 0.28633 |
| 29.4 | 0.44297 | 0.003823 | 0.11205983 | 0.020239 |
| 29.53 | 0.40037 | 0.0041637 | 0.11991892 | 0.012122 |

The most frequently occurring significant periods among controls were instead 28-30d periods (and including the lunar periods ref.^42^ of 27.55d, 29.53d and 29.4d, separately tested) for sleep duration with 13 persons for each period (**SuppTable 1)**. For sleep onset the most frequently occurring significant periods in controls were those of 26d and 27d (and including the lunar periods of 27.32d and 27.21d, separately tested), significantly detectable in 12 persons for each period (**SuppTable 2)**. The about monthly infradian periods (significance: periods 25-31d) are also visible as a notable cluster in the average sleep duration data (**Fig.3 A,B, Table4, SuppTable 1),** while in the average sleep onset data about monthly periods between 32-35d were significant (**Fig.3C,D, Table 4, SuppTable2)**. About-monthly periodicities were not restricted to women (**SuppTables 1,2:** ID blue: man, ID purple: woman).

In order to test, if these about monthly periods arise by a fit of the cosine-wave to just a fraction of the data, we chose the sleep duration dataset that showed these periods prominently, divided the time series into 4 segments (**Fig.3A**, details of segmentation in **SuppFigS3A,B**) and repeated the same analyses. Segment 3 versus segment 4 both cover the final weeks of the data, but differ relative to daylight saving time: segment 3 covers data before and after daylight saving time, while segment 4 only covers data after daylight saving time. We found clusters of significant periodicities in the ∼monthly range in all four segments (**Fig.3E-H)**. In contrast, the weekly 7-day signal (and any period below 10 days) was absent in segments 3 and 4 (**Fig.3E-H, SuppTable 3)**. This suggests that the monthly period in the entire dataset does not arise by an overfitting of the cosine wave to one specific data segment, but is indeed present in multiple fragments of the data.

We next wondered how different the phases in the individual segments are compared to the phases arising from the entire dataset. Cosine fits of the same period could be present in different segments, but show very different phases. Alternatively, the phases of the different segments and those from the entire dataset would be identical or highly similar. The first situation represents a scenario in which the cosine signal arises independently, while the latter scenario suggests that there is a continuous signal present in the entire dataset that can also be detected in the individual segments.

We choose three periods: 7d, 29.53d and 27.55d, as the former period represents a prominent societal signal and the latter two naturally occurring lunar phases. We systematically compared all phases between the individual segments with significant cosine fits versus those in the entire dataset (**SuppFig.S3C-E**, **SuppTable3**). The 7d period exhibited the largest difference (phase in segment 1-entire dataset to segment 1 alone: 19% (calculated as percent difference: (4.62-3.88)/3.88 in percent), see **SuppTable3** for detailed values), phase segment 2-entire dataset to phase segment 2 alone: 1.4%), compared to the 27.55d period (phase in segment 1-entire dataset to segment 1 alone: 9.6%, phase segment 2-entire dataset to phase segment 2 alone: 8.7%, phase segment 3-entire dataset to phase segment 3 alone: 0.1%, phase segment 4-entire dataset to phase segment 4 alone: 0.3%) and compared to 29.53d (phase in segment 1-entire dataset to segment 1 alone: 5.6%, phase segment 3-entire dataset to phase segment 3 alone: 3.2%, phase segment 4-entire dataset to phase segment 4 alone: 0.8%) (**SuppFig.S3C-E**, **SuppTable3**).

This shows that the detection of the two lunar periods is at least as reliable as the detection of the weekly 7d societal period.

In the patient population, infradian periodicities could also be observed (**Fig.3I-L; SuppTables 4,5**). In the individual sleep duration periods of 18d, 38-40d were most abundant (present in 8-9 patients), while for the sleep onset data monthly periods of 24-26d were the most abundant (present in 8-9 patients), while only 5 patients showed significant 7d period for sleep duration and sleep onset (**SuppTables 4,5)**. While it is at present difficult to speculate what the differences in the infradian periods of controls versus patients reflect, it is notable that in neither case the societal work week was the most prominent infradian period.

In the above analyses we defined the longest sleep time (and its corresponding onset) based on sleep end times (see methods). We also tested how the presence of infradian periods was impacted by calculating sleep duration and sleep onset using night sleep start times as the defining timepoint of the major sleep period. Difference in the results using sleep end times versus night sleep start times as defining feature occur when subjects exhibit discontinuous sleep with a major break in between. The use of night sleep start times takes the first portion of this sleep into account, while using sleep end times will account for the later section.

The corresponding tests for infradian periods yielded highly similar results, especially for the control population (**SuppFigS4 A,B,E,F)**. In the patient population a clear cluster of about monthly periods became visible in the sleep onset (**SuppFigS4 C,D,G,H**).

### Analyses of infradian interference patterns and resultant periodicities

One of the puzzling aspects for human about lunar/monthly rhythms is their variability to the extent that they are detected in some individuals and not in others, or even entirely absent in some analyses while present in others ^31–33,43–47^. Our infradian data are not different to this. While the alteration and reduction of lunar/monthly periods in patients may be connected to their disease and/or glucocorticoid treatment, our observations in the control population made us contemplate about two questions: First, what is the meaning of lunar/monthly periodicities being present in individual controls, but only in a minority of the individual (e.g. 32.5% for sleep duration)? Second, what does it mean that only a similar fraction shows weekly periods (e.g. 25% for sleep duration)? We concluded that it is not adequate to ignore one of the two infradian periods- either both are artifacts or both are real. But if both were real, then in fact individual humans may harbor a combination of different infradian periods, due to their exposure to mixed natural environmental and societal periods. We thus wondered whether such multi-infradian periods could generate interference patterns that would deviate from the exact existing natural/societal periods, possibly explaining some of the period variances in our data. We took the three most frequent infradian periods present in our data (7d, 27.55d and 29.5d) and generated an interference pattern (with the simple assumption of equal amplitudes) over the period of more than a year (413 d, **Fig.4A,B**).

**Figure 4.**
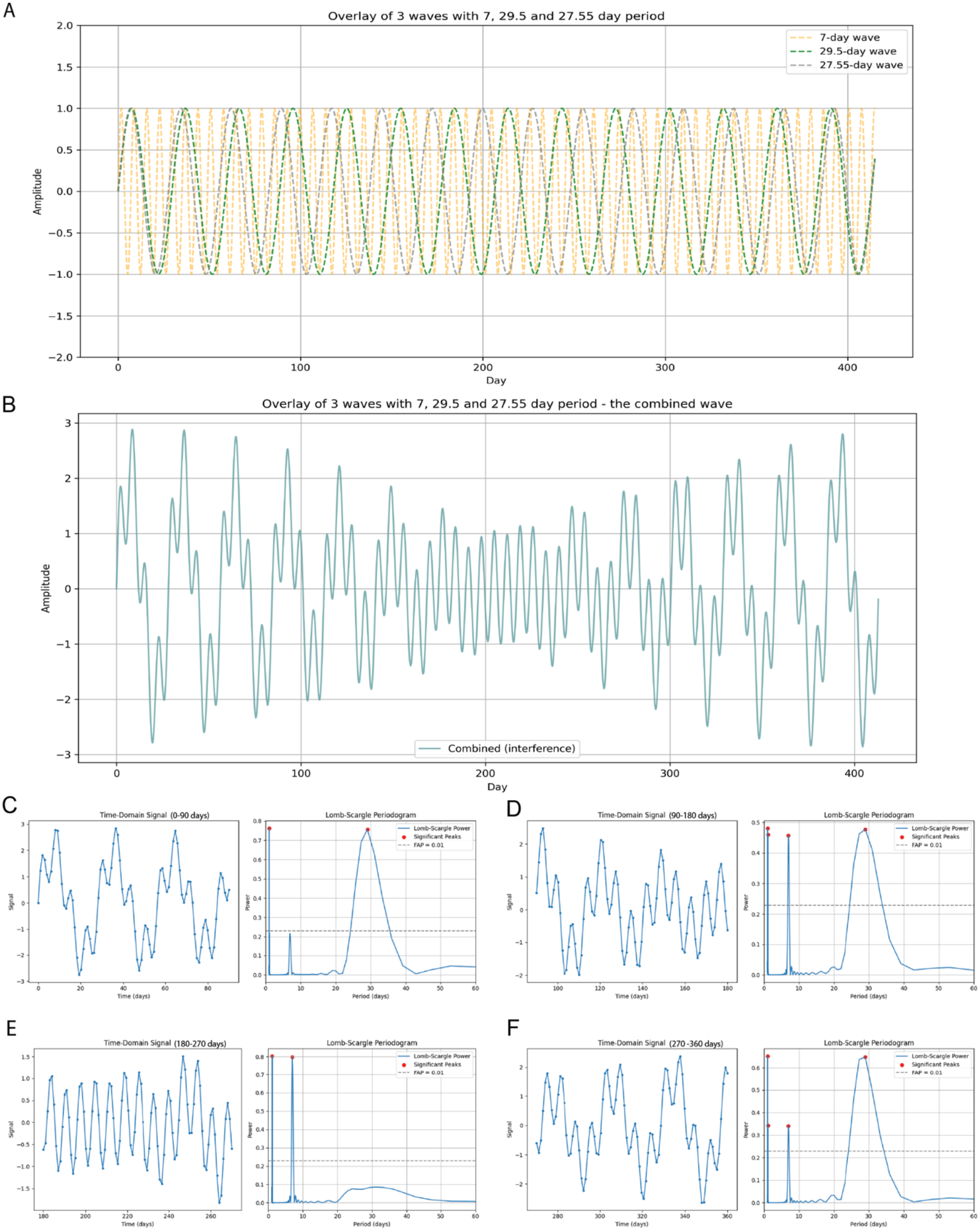
**Modeled interference pattern of three infradian periods and resultant periodicities**: A) Simulation of a combination of a 7 (weekly cycle), 29.53 (synodic moon cycle) and 27.55 (anomalistic moon cycle) day wave. B) Interference of the three waves represented in blue. Subsequent images show the time series plots of this combined wave and its respective Lomb-Scargle periodograms, at different time points-namely C) 0-90 days D) 90-180 days E) 180-270 days and F) 270-360 days respectively. The period of 29.03 days disappears completely in the range of 180-270 days. The resultant periodicities are mentioned in **SuppTable6**.

We noticed that even such a relatively simple interference simulation can result in quite strong effects on the amplitudes over time (**Fig.4B-F)**. First, it is basically impossible to discriminate between the 27.55d and 29.5d peaks, as in periodogram analyses these periods are visible as a more or less broad peak around the monthly period (**Fig.4C-F).** Second, during some times of the interference cycle, the interference modulation results in the loss of any detectable lunar/monthly period, due to destructive interference of the single wave periods (**Fig.4C-F, SuppTable6**). Third, also the 7d period strongly varies in its amplitude and detectability. In our simple analysis it was always detected in the periodogram analyses (**Fig.4C-F)**, but did fall below significance at a certain period of the interference cycle (**Fig.4C).**

The complexity of such patterns will increase the more periods contribute to an interference pattern. In this context we remark that we did not, for example, include seasonal periods, as we are uncertain what the correct assumed period should be.

Upon inspection, it is clear that over longer observation intervals, all original periods will reappear, while shorter windows of observation may hide some of them. Hence, understanding infradian periods improves with long-term longitudinal data. Furthermore, if different infradian periods are present in different individuals (e.g. as modulations of the same molecular processes) it may be possible that they are not at the same phase of the interference cycle.

We propose that interference patterns may hold the potential to explain the varying presence of specific periodicities in datasets, as well as conflicts between reports. Future analyses of period interference data may provide testable predictions for patterns that should occur in data from processes affected by multiple rhythms.

### Patient versus controls performances in psychological tasks are influenced by time of the lunar cycle and by time of day

Previous work provided evidence that some cognitive/psychological performances, such as attention-based tasks, depend on chronotype and time of day, such that early chronotypes exhibit better performances earlier and late chronotypes later during the day ^20,21^.

We therefore analysed the performances of patients versus controls in the cognitive/psychological tasks specifically in the morning and evening, to investigate differences in performance measures with respect to circadian timing. We compared complete cohorts, as well as those split by chronotypes. For the latter, given the low numbers of late-chronotype patients, we focused our analyses on early chronotypes. We opted for analyses by Bayesian statistics as it is considered to provide a better judgement on probability and more nuanced interpretation of the results than classical frequentist procedures ^48,49^.

Out of the five tests, we found evidence for difference in performance measures for three (overview of data distributions for each of the experiments: **SuppFig.S5**, all Bayesian tests performed: **SuppFig.S6, SuppTable 7**). Given previous accounts of the attention-based Psychomotor Vigilance Task (PVT) being sensitive to time of day and chronotype^21^, we started with this test. While we did not observe a significant difference in comparing reaction times between controls and patients for the morning and evening experiments when the total cohorts were tested (**Fig5.A,B, SuppFig.S6**), moderate evidence for differences in reaction times between their respective early chronotype counterparts were observed for the morning experiment (BF_10_ = 2.5) (Fig.4C,D). This increased to substantial evidence in favour of chronotypically early controls reacting faster than chronotypically early patients (BF₋₀ =4.86) (see methods). This difference vanished in evening experiments (**Fig.5C,D**). It can be interpreted such that early chronotype controls possess a reaction advantage over early chronotype patients during their chronobiologically preferred time of day, which vanishes at the disfavoured late time of day.

**Figure 5.**
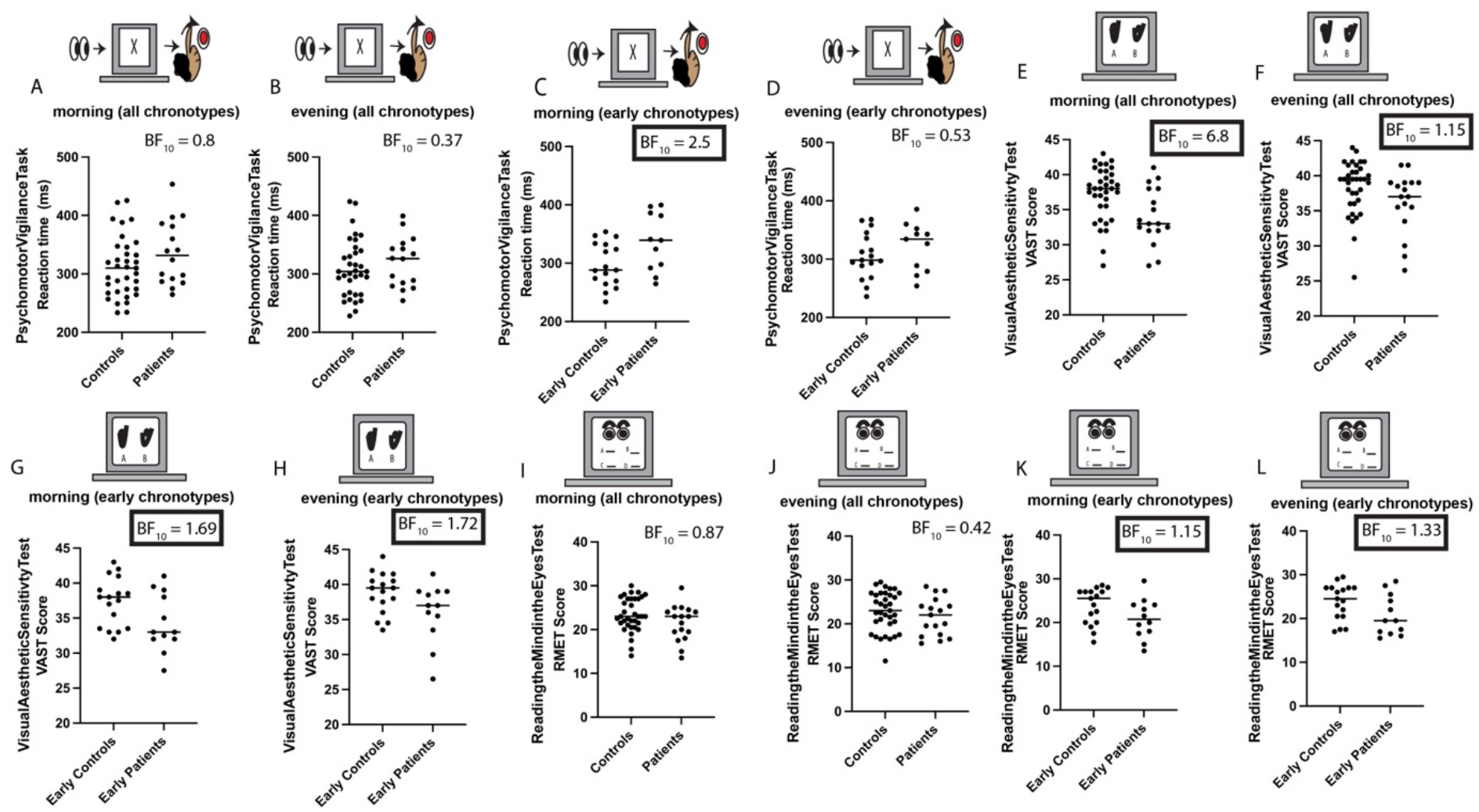
The performance of patients vs. controls in correlation to time of day. **A)** No significant difference in performance between patients and controls in the psychomotor vigilance task in the morning and **B)** evening experiment. **C)** Moderate evidence of a meaningful difference is observed in morning experiments of early chronotype controls vs. patients, but not in the **D)** evening-experiments. **E)** Visual aesthetic sensitivity test (VAST) scores show substantial evidence for a meaningful difference in the morning experiments, while the evidence for differences was weak in **F)** evening experiments. **G,H)** Equally weak evidence of meaningful difference is detected when the test are restricted to early chronotypes in both cohorts during G) morning and H) evening experiments. **I) J)** Reading the mind in the eyes test (RMET) scores show no meaningful differences in performance in I) morning and J) evening experiments when the total cohort is tested. **K)L)** Early chronotype controls vs. patients however, show weak evidence for a meaningful difference in performance in the K) morning and L) evening experiments. BF_10_ in each plot refers to the Bayes Factor in favour of the alternative hypothesis (H1)over the null(H0). BF_10_ > 1 implied evidence in favour of the alternative hypothesis (BF_10_ between 1 to 3: weak evidence, above 3: substantial evidence), BF_10_<1 implied evidence in favour of the null hypothesis^50^. The magnitude indicates the strength of evidence. For data distribution in the individual experiments: **SuppFig. S5**, for all comparisons: **SuppFig. S6.**

Unexpectedly, strong evidence for difference in performances between cohorts in the Visual Aesthetic Sensitivity Test (VAST) was observed for morning experiments (BF_10_ = 6.8), and weak evidence for the same was seen for evening experiments (BF_10_ = 1.15) (**Fig5.E,F**). Very strong evidence was obtained in favour of controls performing better than patients (BF_+0_ = 13.5) during the morning experiments, and moderate evidence for evening experiments probing the same assumption (BF_+0_ = 2.17). When focussing on early chronotypes, the strong evidence for differential performance in morning versus evening experiments disappeared (**Fig.5G,H**), while weak evidence for a time of day independent differential performance remained (morning:BF_10_ = 1.69, evening: BF_10_ = 1.72, **Fig5.G,H**). We found no difference in performance measures for the Reading the Mind in the Eyes Test (RMET) when the cohorts as a whole were compared for both sessions (**Fig5.I,J**), but weak evidence for a significant difference in performance between early chronotypes in both cohorts independent of time of day (morning: BF_10_ = 1.15, evening: BF_10_ = 1.33) (**Fig5.K,L**). Thus, while the results from VAST and RMET comparisons show significant differences in morning and evening experiments, the amount of difference for the VAST depended strongly on the time of day when the test was performed when chronotypes were not taken into account. VAST and RMET results both showed a dependency on chronotypes, as results differed between the total cohort versus early chronotype comparisons.

So far, only few studies have analyzed possible correlations between the lunar cycle and psychological tasks, although evidence from bipolar and schizophrenic patients suggests that - albeit mechanistically unexplained- correlations between psychological states and lunar phases exist ^22,32^. We thus next specifically tested without prior expectations if performance differences of patients vs. controls, and their early chronotypes were correlated with moon phases (**Fig. 6, SuppTable 8, SuppFig.S7**).

**Figure 6.**
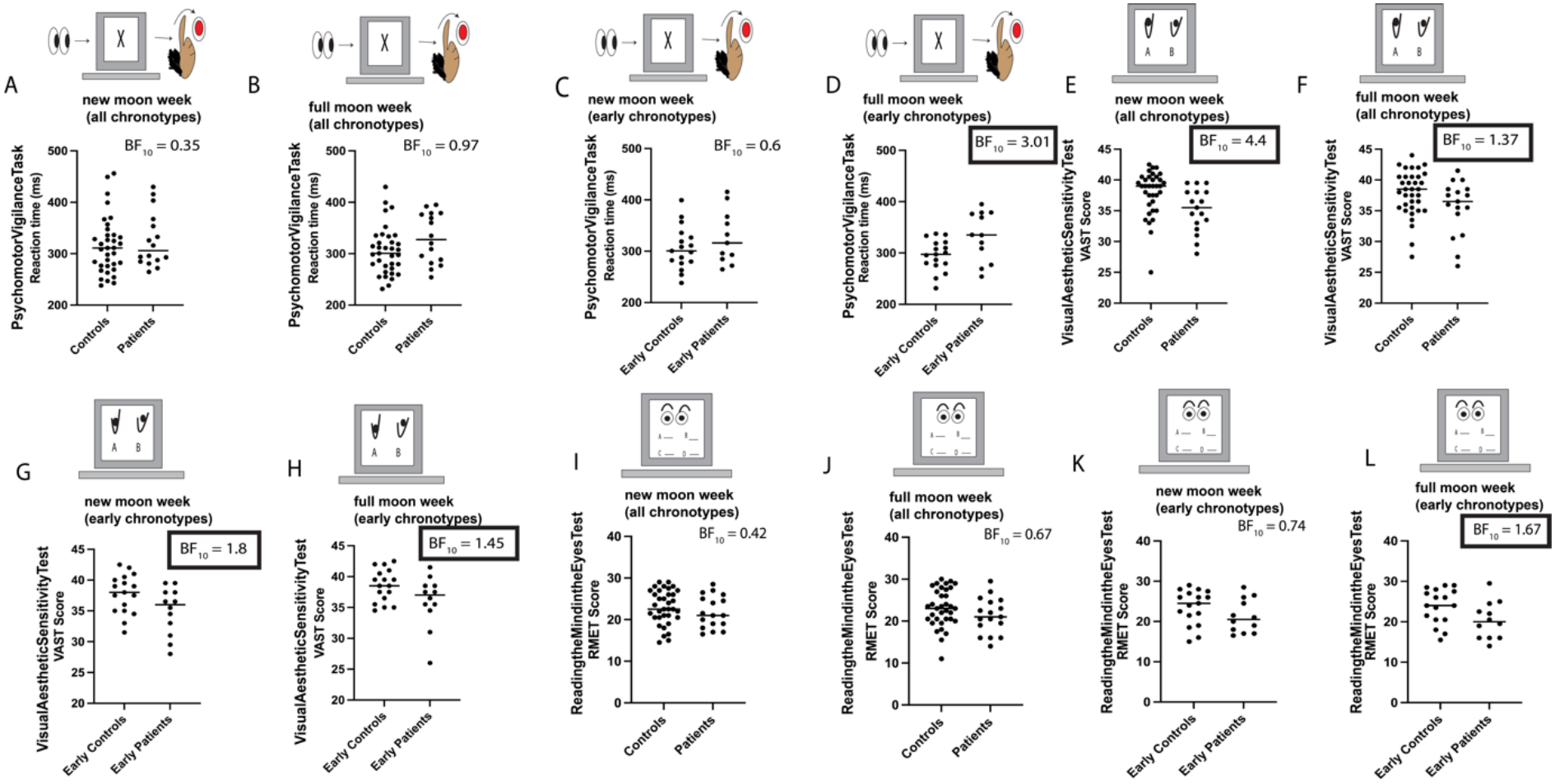
The performance of patients vs. controls in correlation to time of lunar cycle/month. **A)** Patients show no significant difference in performance in comparison to the controls in the psychomotor vigilance task in the new moon and **B)** full moon experiments. No significant difference in performance in this test was observed between cohorts when their respective early chronotypes were considered in **C)** the new moon experiments, but, **D)** substantial evidence for a difference in performance was observed for full moon experiments. **E)** For the visual aesthetic sensitivity test (VAST), substantial evidence for a difference in performance between the cohorts was observed for new moon experiments and **F)** weak evidence for the same for full moon experiments. When performances of the respective early chronotypes in both cohorts are compared, weak evidence for a difference were observed in both **G)** new moon and **H)** full moon experiments. **I)J)** Reading the mind in the eyes test (RMET) scores showed no significant difference in performance between cohorts for new moon and full moon experiments. Comparing performance measures between their respective early chronotypes showed **K)** no significant difference for the new moon experiments, but showed **L)** weak evidence for difference in the full moon experiments. BF_10_ in each plot refers to the Bayes Factor in favour of the alternative hypothesis (H1) over the null (H0). BF_10_ > 1 implied evidence in favour of the alternative hypothesis (BF_10_ between 1 to 3: weak evidence, above 3: substantial evidence), BF_10_<1 implied evidence in favour of the null hypothesis^50^. The magnitude indicates the strength of evidence. For data distribution in the individual experiments: **SuppFig. S5**, for all comparisons: **SuppFig. S7.**

Unexpectedly, we found performance differences between cohorts for the Psychomotor Vigilance Task (PVT) and the Reading the Mind in the Eyes Test (RMET) that were sensitive to the time of the lunar cycle (time of day vs. time of lunar cycle were shuffled, **Fig.1A**). While the PVT results showed no significant difference in reaction times when the full cohorts were compared (**Fig.6A,B)**, the comparison between early chronotypes in experiments performed during the full moon time returned Bayes factor (BF_10_) of 3.01, implying substantial evidence for a difference in performance (**Fig.6D)**. The assumption that controls performing better than the patients is even supported by strong evidence (BF₋₀ = 5.87) for the same monthly/lunar time point. This difference was absent when the experiments were performed during new moon (**Fig.6C**). A trend for this difference in PVT performance is already visible in the total patient vs. control population, but becomes stronger when only the early chronotypes are considered. This may suggest that early chronotypes are more susceptible to lunar/monthly time.

We also observed significant differences in performance for the Visual Aesthetic Sensitivity Test (VAST) between cohorts, similar to the morning versus evening test performance comparison (**Fig.5E-H**). Here, the experiments performed during the week of new moon show the strongest evidence toward a difference in performance with BF_10_=4.4 and the controls performing better than the patients with BF_+_₀ = 8.7 **(Fig.6E)**. The experiments performed during the week of full moon show weaker evidence for a difference BF_10_=1.37 and moderate evidence for the controls outperforming the patients BF_+_₀ = 2.62 (**Fig.6F).** Comparison between early chronotypes also showed significant differences, albeit with equal and weaker evidence for the experiments during the new moon week (BF_10_=1.8) and full moon week (BF_10_=1.45) (**Fig.6G,H)**. When testing the assumption of a better performance of the control population then stronger evidence was present for tests performed during the new moon week (BF_+_₀ = 3.45) than during the full moon week (moderate evidence: BF_+_₀ = 2.76).

When investigating the results of the early chronotypes for the RMET, we noticed weak evidence for a difference in performance arising from experiments during the full moon week (BF_10_=1.67), becoming substantial evidence when testing the assumption that controls performing better than the patient cohort. No evidence for performance difference were statistically supported in experiments performed during the new moon week (BF_10_=0.74) (**Fig. 6K,L)** or when the cohorts were analyzed without taking chronotype into account (**Fig.6I,J**). In summary, these analyses suggest that control and patient cohorts can differ significantly in attention and emotion recognition/social sensitivity at specific biological times, and that certain psychological tests are susceptible to time of day and/or lunar month, as well as the chronotypes of their participants.

## Discussion

We collected and analyzed continuous, three months chronobiological datasets, as well as cognitive questionnaires for healthy subjects and patients diagnosed with primary adrenal insufficiency (i.e. autoimmune adrenalitis, Addison’s disease), under hydrocortisone therapy (with stable doses of immediate release hydrocortisone). Participants in the study attended experiments online and were monitored for their sleep parameters via actimetry devices that they wore on the wrists of their non-dominant hand. The study was hence conducted in the ‘wild’, devoid of confinements due to restricted laboratory settings.

This allowed us two levels of analysis. First, for human studies, the length of this continuous tracking is still rare, and hence allowed us to analyze circadian and infradian rhythms in healthy human subjects from the same geographic location under “everyday” situations. Second, it also permits new perspectives into chronobiological and different psychological parameters of patients with adrenal insufficiency under cortisol treatment. This explorative overview may guide future analyses.

Consistent with previous studies ^51,52^, chronotypes calculated from the questionnaire and actimetry were found to be highly correlated for both cohorts. Minor variations in the patient cohort may likely be caused by glucocorticoid replacement, timing of administration of the drug, and possibly additional hormonal alterations ^53^.

The main aspect that initiated the study was the concern that the intake of glucocorticoids as done by the patients at times that do not exactly correspond to the normal endogenous secretion timing may cause disruption of the circadian clock, which should be observable in the chronotype and diel sleep parameters of the patient cohort. Overall, it can be concluded that the disease in combination with the self-controlled intake of glucocorticoids during the morning (as performed by this patient cohort) leads to relatively minor differences in the diel chronobiological parameters. The major detectible difference is an average earlier sleep onset. This should hopefully not cause major disadvantages in daily life. This judgement is consistent with the results from the psychology-based questionnaires.

All patients investigated in this study were treated by immediate release hydrocortisone taken twice daily with the maximum dose immediately in the morning in accordance to current guidelines ^54^. It has previously been shown that switching from conventional glucocorticoid replacement therapy to a once-daily modified release formulation might restore a more physiological circadian rhythm that translates into improvements in body weight and systemic inflammation ^55^. Our results are in line with observations that patients with primary adrenal insufficiency exhibit a mild circadian dysregulation despite regular state-of the art treatment ^56^. Part of our study consisted of explorative analyses of infradian rhythms and to which extent lunar/monthly cycles may influence human sleep/wake behaviour and/or psychology. The topic has been under vivid discussion for decades (e.g. ref.^16,22,23,42,57,58^). While our analyses will not conclude this discussion, we believe they provide interesting perspectives.

We find significant monthly (and lunar) periodicity in the daily major sleep episodes (maximum sleep duration data) of the controls. This occurred irrespectively whether the longest sleep duration was calculated based on beginning or end of sleep. Monthly (32-35d) and semimonthly (14d,15d) periods are also present in the sleep onset data, although for sleep onset the infradian period that was present in most non-patient participants was 40d.

Of note, the main lunar periods (29.53d and 27,55d) are both more often present in the sleep duration data of controls than the 7d signal of the societal work week (or 8d or 9d periods). One may ask as a thought experiment how this result may be considered, if the inverse (7d periods more frequent than lunar periods) would have been the case. It would likely be easily accepted, as the work week is so prominently on our minds.

Given our observation of the large number of individual control participants having significant periodicities in the monthly/lunar range, the 20-30d ‘cluster’ of periodicities being significantly detectable in the whole dataset, as well as the segmented time series show that there is a prominent monthly/lunar signal present that cannot be easily dismissed and requires future investigations.

But how could such lunar periodicities arise? It may be explained by a partially free-running period of a weakly entrained human population: If humans possess an about monthly (i.e. circalunar) oscillator^59^, like the menstrual cycle^60^, but also regulating other processes, it is likely that our modern environments will only be able to weakly synchronize (entrain) such oscillators, as we are exposed to a flurry of unnatural timing signals.

Notably, the monthly periods were not restricted to biological females, but also present in biological males, thus the menstrual cycle cannot be the origin of the observed signal alone.

It is possible that the wider and longer period range and the absence of these periods in certain sections of the data reflects such weakly entrained oscillators in the tested populations. It should also be noticed that our relatively simple test of period interferences already suggests that monthly periods can occasionally disappear due to multi-wave interference patterns.

Patients show altered infradian period patterns, which present an interesting case for future investigations providing insight how an altered HPA axis signalling may contribute to infradian timing.

For the psychology-based questionnaires, we observed that three (PVT, VAST, REMT) out of our five tests showed sensitivity for chronobiological parameters in the control to patient comparison. In all cases this included relevance of chronotype, and/or time of day/lunar month. We noticed that with an identical testing approach, a consideration of the lunar cycle had about the same (even slightly stronger) influence like time of day for the PVT that measured attention, which had been documented previously to be sensitive to daily time ^21,61^.

As the same tests are sensitive to chronobiological variables, it suggests that they may share underlying mechanisms, although-given their diversity-it is difficult to anticipate what this could be.

As a minimum, our work provides evidence for complex interactions between chronotype of participants, time of day and lunar month impacting on the test scores under natural home conditions. The differences in performance that was observed in both the daily and lunar perspectives in this study is definitely an aspect to be looked into with further questionnaires and larger sample sizes. This was not a matter of a few outliers, but was consistent between the two different tests for each time point that the participants performed (see supplemental material). Thus, just interpreting these results as another set of statistical outliers is not very plausible.

A frequently asked question, that arises if one considers that there may be influences of the lunar environmental cycle on human biology, is how should humans sense it? Lunar light appears implausible, given a) the amounts of artificial illumination that modern humans in most areas (including our cohorts) are exposed to and b) the fact that humans are a day-active (diurnal species). Could it be a superimposed social (i.e. calendar) or non-light environmental lunar cues ^35^? It is clear that this remains as an open question, but we should not close our eyes for the possibility that lunar timing also matters for humans, as – for the biologists-we are just another type of animal.

## Methods

### Participants

The study has been approved by the Ethic commission of the Medical University of Vienna, Austria, EK Nr: 2106/2021.

22 patients with autoimmune adrenalitis and 40 control subjects of comparable age (53.77±17.27 vs 47.77±14.94 years) and sex (15f/7m vs 31f/9m) were recruited for the study.

Healthy control participants were recruited via the Student Participant Platform provided by the Cognitive Science hub of the University of Vienna, and via advertisement. The patient population was recruited by co-author Dr. Peter Wolf from the Medical University of Vienna. Inclusion criteria for the patients were biochemically confirmed primary adrenal insufficiency, and undergoing stable hydrocortisone replacement therapy for at least three months prior to study related activities. Baseline characteristics of included patients are reported in detail in **Table 5**. Exclusion criteria for the controls were age < 18 years and history of chronic diseases. Within the control population, 4 participants took regular medication for hypertension, 1 participant for arthritis, 1 participant for diabetes and 1 participant for gastritis. All participants were provided a detailed description of the study and instructions of how to handle the actimetry watch for the experimental time period. The study was approved by the ethics committee of the Medical University of Vienna and all participants were requested to sign a detailed consent form as per the guidelines from the Medical University of Vienna (EK number 2106/2021). Study related activities were conducted according to the declaration of Helsinki. All participants gave written informed consent before any study related activities.

**Table 5:** Baseline characteristics of the participant population.

| **Characteristics** | **Patients** | **Controls** |
|---|---|---|
| Number of participants | 22 | 40 |
| Age (years) | 53.77±17.27 | 47.77±14.94 |
| Sex | 15f/7m | 31f/9m |
| Mean daily dose of hydorcortisone (mg) | 20.9 | - |
| Mean daily dose of fludrocortisone (mg) | 0.097 |  |
| Evening doses of hydrocortisone?(Yes/No) | No |  |

One person from the patient group only contributed data from the actimetry readings and did not provide data via online experiments. One person from the control group, and two from the patient group terminated the study after the first set of online experiments.

### Study design

The study period was from August to December 2022. Participants were asked to wear the actimetry watch for the study period, which was 12 weeks starting from the time the watches were worn by an individual participant. During the experimental time period, all participants were presented with a set of questionnaires and psychology-based tasks for a minimum of four times, scheduled equally for morning and evening hours, via the web-based platform Labvanced ^62^. The experiment timeline is reported in **Table 1** and a scheme of the study is presented in Figure 1.

### Online experiments

An online platform called Labvanced^62^ was used to create and run the experiments directly in the browser. Each online experiment consisted of the Munich Chronotype Questionnaire^13^, an additional survey based on the factors that might influence the chronobiological profile of an individual, questionnaires that check the general well-being of the person, and miniature versions of five psychology-based tasks.

Participants were notified five days prior to the start of each online experiment via email, wherein they were given a link to the experiment, and a password to access it, along with details of how to navigate through the experiment, which could be accessed remotely. The online link was open for from 5AM to 9 AM for morning sessions and from 6 PM to 10 PM for evening sessions (details in **Table1**). All participants were instructed to use a computer for doing the online experiment and to completely finish the experiment once started. Results from only the first four set of experiments were considered in the analyses since they were the ones wherein maximum number of people from both cohorts participated. Of these, the first two were experiments conducted in the morning and the second two were conducted in the evening. The reader may refer to **Suppl.Fig S5** for visualization of performance measures of each test for each cohort. Due to the low number of individuals for late chronotype, intermediate and late chronotypes were analyzed as one group and their performance were compared with that of the early chronotypes.

### Actimetry

The ActTrust2 from CONDOR instruments (ActTrust2, Condor Instruments Ltda, SP, Brazil) was used to monitor the sleep, temperature and light reception of the participants. The participants were instructed to wear the instrument for the whole experimental time period. All measurements registered by the watch were analyzed at the end of each period by connecting the watch with the suitable software. There was no wireless data transfer during the study period. Only the study specific subject ID, but no other identifying variables was entered in the actimetry software to ensure the pseudonymization of data. Sleep parameters of each participant were extracted using the ActStudio software provided by CONDOR instruments. Due to unforeseen premature battery draining of the actimetry device, the device had to be recharged and replaced for each participant in the middle of the experimental time period (October 10 to November 8, 2022). The consequent gaps in data and gaps due to participants taking off the watch in between, were filtered out using the Chronosapiens software (^©^ 2020 Chronsulting UG ^13^). Details of the watch exchange for each participant is mentioned in **SuppTable 9**. Actimetry data for control participants after 9/12/2022 and for patient participants after 30/11/2022 were not included in the sleep parameter calculations to only include the data from the maximum number of participants and to avoid any results being influenced by select few participants who ended the study period much later.

### Sleep parameters

The sleep parameters (sleep onset and duration) were extracted from the actimetry data for each individual using the ActStudio software from CONDOR instruments and the Chronosapiens software (^©^ 2020 Chronsulting UG ^13^). Sleep duration was calculated as the duration of the longest sleep episode of each individual, in minutes. We tried filtering major sleep episodes using both sleep start and end times. When sleep start times of individual participants were used, we noticed that some instances of maximum sleep duration were omitted - specifically when individuals went to bed twice on the same day (for example at 1:00 and at 22:00), and during sleep disturbances. Therefore, sleep end times were used for filtering to avoid errors.

Sleep onset was calculated as the time taken by an individual to go to bed from the time of sunset of that particular day, with respect to the major sleep episode considered. This was then corrected for sunsets ^33^(i.e. change in sunset times of all days were subtracted from the sunset of the first day) and for DST change (ie. the one-hour shift after the 29th of October 2022 has also been removed). Both these parameters were averaged for each cohort for each day and plotted against the respective dates to check for trends if any. To study the periodicity in sleep parameters, we fit sinusoids with periods ranging from 7d-40d with a one day spacing between the different tested periods, along with periods that correspond to specific lunar periods (namely, 29.53d,29.4d,27.55dd,27.32,27.21d,14.77d,13.78d and 13.6d).

### Assessment of chronotype

Chronotypes of participants were assessed via the Munich Chronotype questionnaire^13^ which basically consists of questions about the sleep and activity time of the individual, asked separately for work days and work free days. The MCTQ-proxy for chronotype is based on the assumption that sleep timing on work-free days is highly influenced by the circadian clock. Therefore, chronotype (MSFsc) can only be calculated when people do not use an alarm clock to wake up on work free days. Chronotype could not be calculated for individuals who reported using an alarm clock to wake up on work free days. To exemplify, if an individual starts sleeping at midnight, wakes up at 8 AM and requires no correction for sleep debt, the MSFsc–i.e. chronotype–is 4. High and low scores on these scales identify evening-type and morning-type individuals, respectively, whereas intermediate scores refer to neutral types. Since the current study falls within the geographical region as considered in the work of Kantermann et al^17^, chronotypes in our study were segregated to early: MSFsc < 3.5, intermediate: 4.5 > MSFsc > 3.5 and late: MSFsc > 4.5, with reference to their work. Chronotype calculations from actimetry data were obtained using the Chronosapiens software (^©^ 2020 Chronsulting UG^13^).

### Psychology-based tasks and performance measures

Miniature versions of of five psychology-based tasks that tested attention, emotion recognition and social sensitivity, aesthetic sensitivity, face matching, and implicit association of concepts were used in this study. Details of each task are as follows:

### Attention

A miniature, modified version of the psychomotor vigilance task (PVT)^63–65^ was used. The PVT test measures sustained or vigilant attention by recording response times (RT) to visual or auditory stimuli that occur at random inter-stimulus intervals. It is widely used to test sustained attention in the circadian domain^21,61^. In the current study, we used visual stimuli (a cross mark ‘X’) that occurred 10 times for each individual experiment. A response was considered valid only if the RT is greater than or equal to 100 m seconds^66^. Any RT greater than or equal to 500 m sec is a lapse^65^ and was not considered. We considered the average reaction time (RT)^64^ of each participant for each experiment as a performance measure.

### Emotion recognition and social sensitivity

Reading the mind in the eyes test (RMET) was used to evaluate emotion recognition. This test assesses the ability of a person to recognize complex mental states as expressed by the human eyes and is an adult test of social sensitivity^67^. Participants are given photographs of 36 different pairs of eyes and are asked to judge what mental state that the people in the photograph is in, by choosing one of four options of words that they think best describes what the person in the photograph is experiencing or thinking. There are ‘correct’ responses to the test which are based on majority responses from a number of expert judges from a healthy population^67,68^. The performance measure here is the number of correct responses in this test, and it is reported that individuals have to score 13 or above out of 36 to perform significantly above chance^67^.

### Aesthetic sensitivity

The Visual Aesthetic Sensitivity Test (VAST) was used to test for aesthetic sensitivity, wherein participants are shown 50 pairs of seemingly likely paintings, one pair at a time, and are asked which of them seem more aesthetically pleasing than the other^69^. Each pair of artworks are very similar to each other, and are abstract, in black and white. They are designed by an artist, focusing predominantly on content, color and complexity and removing any higher associations or meanings,^70^ with one in each pair changed to be less ‘aesthetically pleasing’ than the other by incorporating certain intentional faults in design^69^. The stimuli pairs were rated by art experts and the ones that were chosen to be aesthetically ‘better’ among each pair, were those that appeared objectively superior in terms of its aesthetic quality or beauty, featuring its symmetry, balance, etc^70^. The performance measure here is the number of correct responses in this test.

### Face matching

The Glasgow Face Matching Test (GFMT)^71^ was used here to test the participant’s ability to match unfamiliar faces. This test usually asks participants to match two images of faces in the same view, but taken with different cameras. The GFMT that we have used in this study, called the GFMT2, is a revised version of the GFMT, which includes variation in head angle, pose, expression, and subject to camera distance^72^. The version of the Glasgow Face Matching Test used in our study is the short version of the GFMT2 - more specifically, the GFMT2-SA, consisting of 40 pairs of faces^72^. The performance measure here is the number of correct responses.

### Implicit association of concepts

The Implicit Association Test is used here, which is one of the most frequently used measurements of implicit associations – it measures strengths of differential association of concepts with attributes^73,74^. In this study, we measured the association of brightness with positivity, following the works of Specker at al ^75^. Participants are presented with images of the colour blue in various shades, followed by positive and negative adjectives, and later a mix of both these elements together. They are asked to place their hands on the keyboard so that you’re the left index finger is on the ‘A’ key and the right index finger is on the ‘L’ key, each associated with ‘light’/‘dark’ or ‘positive’/‘negative’ responses respectively depending on the combination of the two elements. The reaction times with which the participant responds to the combinations presented to them is recorded. The performance measure used was the D score, as recommended by Greenwald et al ^74^, which is the difference between the mean reaction times of the incongruent combinations from the congruent combinations divided by the pooled standard deviation of the two. The D score ranges from –1.5 to +1.5, and scores of > 0.65 are seen as large effects. Since the IAT is a relative measure, a positive D-score indicates a larger association between brightness and positivity than brightness and negativity. As a consequence, this also means a larger association between darkness and negativity than darkness and positivity.

### Data processing and analysis

Data processing and analyses were performed primarily using the Python programming language (Python Software Foundation, https://www.python.org/) and R Statistical Software (v4.1.2; R Core Team 2021).

The Kolmogorov-Smirnov test was used to understand differences in distribution of chronotypes between the patient and control cohort. The Mann-Whitney U test was used to compare the differences in chronotypes between cohorts. One-way ANOVA was used to test for significant differences in sleep parameters between the cohorts.

Linear Mixed Model analyses were used to better understand differences in the sleep parameters. These analyses also account for within-subject correlation, unequal number of observations and missing measurements. Individual differences in baseline sleep measurements and repeated nature of observations are hence considered here. Subject was included as a random intercept, while group (control or patient) and day of observation (centered, calculated by subtracting the overall mean monitoring day from each observation’s original day value) were included as fixed effects.

Two models were considered to evaluate both sleep onset and sleep duration. The first model is specified as:

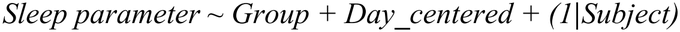

And the second model is specified as:

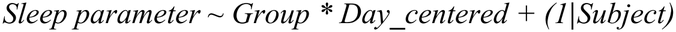

To understand whether the rate of change of the parameter over time differed between groups. Rhythmicity in sleep parameters were assessed using GLMM cosinor package^76^in R studio. The following syntax was used for fitting the sleep data with sinusoids of various periods and checking the significance of the fit:

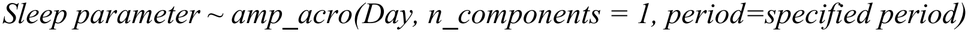

where *Day* is the number of days starting from the first day of data collection.

Raw data was used for examining periodicity in both sleep parameters, except for correction for sunsets and DST in the sleep onset data. The IDs of individual participants were controlled for, but the type of day (weekdays/weekends) was not.

Segmentation of the time series was done as in **SuppFigS3** and the same rhythmicity analysis was repeated for each segment.

Simulation of waves with different periodicities was done using the Python programming language and the corresponding Lomb-scargle periodograms (in **Fig.4**) were computed using the astropy package ^77^.

To compare performance measures in tasks within and between cohorts, we used the Bayesian approach^50,78^. The Bayes Factor was computed using the statistical analysis program JASP^79^. We used Bayesian Independent samples t-test for the analyses. Bayes Factor or BF_10_ used here, is the ratio of likelihood of the observed data under the alternative hypothesis (H1) to the likelihood under the null hypothesis (H0). BF_10_ greater than 1 implied evidence in favour of the alternative hypothesis (BF_10_ between 1 to 3 are considered weak evidence, and above 3 are considered to be substantial evidence), and less than 1 implied evidence in favour of the null hypothesis^50^. The magnitude indicates the strength of evidence. Initial analyses focused on understanding differences in performances between cohorts. Additionally, we also ran tests with the alternative hypothesis that the patients had lower performance measures than the controls for all cases wherein a significant difference between cohorts were obtained in the analyses. These are represented as BF₋₀ or BF_+_₀ in the results. All computed Bayes factors are compiled in **SuppTable 7** and **SuppTable 8.**

## Acknowledgement

We are grateful to all members of the Tessmar-Raible, Raible and Leder EVA-labs for help and constructive discussions, as well as to Till Roenneberg for his detailed input and highly valuable feedback on the data analysis and for the Chronosapiens software. We also much like to thank David Cserjan and Dani Beigler of the former Cognitive Science Research hub in recruitment of the control population and continuous logistics support for the study.

## Funding

This work was supported by

Helmholtz Society, distinguished professorship by the Alfred Wegener Institute Helmholtz Centre for Polar and Marine Research (K.T-R)

H2020 European Research Council, ERC Grant Agreement #819952 (K.T-R)

Austrian Science Funds (FWF), SFB F78 (K.T-R; https://doi.org/10.55776/F78)

Human Frontier Science Program (HFSP), #RGP021/2024, https://doi.org/10.52044/HFSP.RGP0212024.pc.gr.194174 (KT-R).

Austrian Science Funds (FWF), Cluster of Excellence “Neuronal Circuits in Health and Disease” 10.55776/COE16. (KT-R)

The Vienna Doctoral School “Cognition, Behavior & Neuroscience” (L.K.)

None of the funding bodies was involved in the design of the study, the collection, analysis, and interpretation of data or in writing the manuscript.

