## Supplementary Tables for "Circadian and infradian patterns in continuous three-month actimetry recordings and psychological tests of adrenal insufficiency patients and controls": Supplementary_table_3_acrophases and nearest calculated peaks .docx

|  | 7 days | | | 27.55 days | | | | | 29.53 days | | | |
| --- | --- | --- | --- | --- | --- | --- | --- | --- | --- | --- | --- | --- |
|  | Whole dataset | Segment  1 | Segment  2 | Whole dataset | Segment  1 | Segment  2 | Segment  3 | Segment  4 | Whole dataset | Segment  1 | Segment  3 | Segment  4 |
| Acrophase (rad) | 3.49 | 4.15 | 5.86 | 3.95 | 3.57 | 2.0 | 0.52 | 5.62 | 3.0 | 3.17 | 0.18 | 5.71 |
| Segment1(nearest peak in days) | 3.88 | 4.62 |  | 17.3 | 15.64 |  |  |  | 14.11 | 14.9 |  |  |
| Segment2(nearest peak in days) | 45.88 |  | 46.53** | 44.85 |  | 48.78** |  |  | 43.64 |  |  |  |
| Segment3(nearest peak in days) | 73.88 |  |  | 72.4 |  |  | 72.29** |  | 73.17 |  | 70.83** |  |
| Segment4(nearest peak in days) | 80.88 |  |  | 99.95 |  |  |  | 99.63** | 102.70 |  |  | 101.83** |

TableS3: Table with the acrophases and nearest calculated peaks (of the respective waves) close to the first day of the study and the start of each segment, for the best fitting sine waves for the period of 7, 27.55 and 29.53 days. This is calculated for the whole dataset, and each segment separately for the three waves. The column with values for nearest peaks for the whole dataset is what one would expect for each separate segments. The subsequent columns contain the observed values for each separate segments. Values with double asterisk (**) in a particular column, represents data that is transformed to match the start of a particular segment, had it been part of the whole time series, in order to compare it with the expected values in the column with calculations from the whole dataset. Segment 1 starts at day 1, 2 at day 40, 3 at day 70 and 4 at day 75. For example, in the column with segment 2 for the 7 day wave, we see data that is transformed to match the start of segment 2 (6.53+40 = 46.53**). The difference of the expected value of the nearest peak from the observed, would hence be 0.65 days (46.53-45.88 days). The delta between observed and expected values we observe here are of less than a day. For the period of 27.55 days, we see differences both less than a day (for example, segment 4 versus the whole dataset being 0.32days) and greater than a day here (for example, segment 1 versus the whole dataset being 1.66 days, segment2 versus the whole dataset being 3.93 days).For the period of 29.53 days, we observe differences both less than a day (for example, segment 1 versus the whole dataset being 0.79 days) and greater than a day here (for example, segment3 versus the whole dataset being 2.34 days).
