## Supplementary Tables for "Circadian and infradian patterns in continuous three-month actimetry recordings and psychological tests of adrenal insufficiency patients and controls": Supplementary_table_6_Periodicities_for_simulated_waves.docx

| **Periodicity observed for combination of : 7 ,29.53 and 27.55 waves** | | | |
| --- | --- | --- | --- |
| **0-90 days** | **90-180 days** | **180-270 days** | **270-360 days** |
| 1.05 | 1.05 | 1.18 | 1.05 |
| 29.03 | 1.18 | 6.98 | 1.18 |
|  | 6.98 |  | 6.98 |
|  | 29.03 |  | 29.03 |

TableS6: The significant periods observed for the combination of a 7 (weekly cycle), 29.53 (synodic moon cycle) and 27.55 (anomalistic moon cycle) day wave, when analysed using a Lomb-Scargle periodogram.
