## Supplementary Tables for "Circadian and infradian patterns in continuous three-month actimetry recordings and psychological tests of adrenal insufficiency patients and controls": Supplementary_table_7_BayesFactors_daily_timing.docx

| **Test_comparison** | **Bayes Factor (BF_10_)** | **BF₋₀ / BF_+_₀** |
| --- | --- | --- |
| PVT_Morning experiments | 0.8 | - |
| PVT_Evening experiments | 0.37 |  |
| PVT_Morning experiments (between Early chronotypes) | 2.5 | BF₋₀ = 4.86 |
| PVT_ Evening experiments (between Early chronotypes) | 0.53 | - |
| VAST_Morning experiments | 6.8 | BF_+_₀ = 13.5 |
| VAST_ Evening experiments | 1.15 | BF_+_₀ = 2.17 |
| VAST_Morning experiments (between Early chronotypes) | 1.69 | BF_+_₀ = 3.23 |
| VAST_ Evening experiments (between Early chronotypes) | 1.72 | BF_+_₀ = 3.29 |
| GFMT_Morning experiments | 0.3 | - |
| GFMT_ Evening experiments | 0.36 | - |
| GFMT_ Morning experiments (between Early chronotypes) | 0.48 | - |
| GFMT_ Evening experiments (between Early chronotypes) | 0.53 | - |
| IAT_ Morning experiments | 0.3 | - |
| IAT_ Evening experiments | 0.53 | - |
| IAT_ Morning experiments (between Early chronotypes) | 0.35 | - |
| IAT_ Evening experiments (between Early chronotypes) | 0.45 | - |
| RMET_ Morning experiments | 0.87 | - |
| RMET_ Evening experiments | 0.42 | - |
| RMET_ Morning experiments (between Early chronotypes) | 1.15 | BF_+_₀ = 2.15 |
| RMET_ Evening experiments (between Early chronotypes) | 1.33 | BF_+_₀ = 2.5 |

TableS7: Bayes factors for all comparisons with respect to daily timing. Bayes factor greater than 1 points toward evidence in favour of the alternative hypothesis, less than 1 implies evidence in favour of the null hypothesis. . Tests with the alternative hypothesis that the patients had lower performance measures than the controls are reported as as BF₋₀ or BF_+_₀ for all cases wherein a significant difference between cohorts were obtained in the analyses.
