## Supplementary Tables for "Circadian and infradian patterns in continuous three-month actimetry recordings and psychological tests of adrenal insufficiency patients and controls": Supplementary_table_8_BayesFactors_lunar_timing.docx

| **Test_comparison** | **Bayes Factor (BF_10_)** | **BF₋₀ / BF_+_₀** |
| --- | --- | --- |
| PVT_NewMoon Experiments | 0.35 | - |
| PVT_FullMoon Experiments | 0.97 | - |
| PVT_NewMoon Experiments  (between Early chronotypes) | 0.6 | - |
| PVT_ FullMoon Experiments  (between Early chronotypes) | 3.01 | BF₋₀ = 5.87 |
| VAST_ NewMoon Experiments | 4.4 | BF_+_₀ = 8.7 |
| VAST_ FullMoon Experiments | 1.37 | BF_+_₀ = 2.62 |
| VAST_ NewMoon Experiments  (between Early chronotypes) | 1.8 | BF_+_₀ = 3.45 |
| VAST_ FullMoon Experiments  (between Early chronotypes) | 1.45 | BF_+_₀ = 2.76 |
| GFMT_ NewMoon Experiments | 0.3 | - |
| GFMT_ FullMoon Experiments | 0.4 | - |
| GFMT_ NewMoon Experiments  (between Early chronotypes) | 0.4 | - |
| GFMT_ FullMoon Experiments  (between Early chronotypes) | 0.85 | - |
| IAT_ NewMoon Experiments | 0.41 | - |
| IAT_ FullMoon Experiments | 0.33 | - |
| IAT_ NewMoon Experiments  (between Early chronotypes) | 0.36 | - |
| IAT_ FullMoon Experiments  (between Early chronotypes) | 0.43 | - |
| RMET_ NewMoon Experiments | 0.42 | - |
| RMET_ FullMoon Experiments | 0.67 | - |
| RMET_ NewMoon Experiments  (between Early chronotypes) | 0.74 | - |
| RMET_ FullMoon Experiments  (between Early chronotypes) | 1.67 | BF_+_₀ = 3.19 |

TableS8: Bayes factors for all comparisons with respect to monthly (moonphase) timing. Bayes factor greater than 1 points toward evidence in favour of the alternative hypothesis, less than 1 implies evidence in favour of the null hypothesis. Tests with the alternative hypothesis that the patients had lower performance measures than the controls are reported as as BF₋₀ or BF_+_₀ for all cases wherein a significant difference between cohorts were obtained in the analyses.
