## Supplementary Material for "Circadian and infradian patterns in continuous three-month actimetry recordings and psychological tests of adrenal insufficiency patients and controls"


Supplementary Material contains:

Supplementary Figures S1-S7 (included in this document)

Supplementary Tables 1-9 (separate documents)

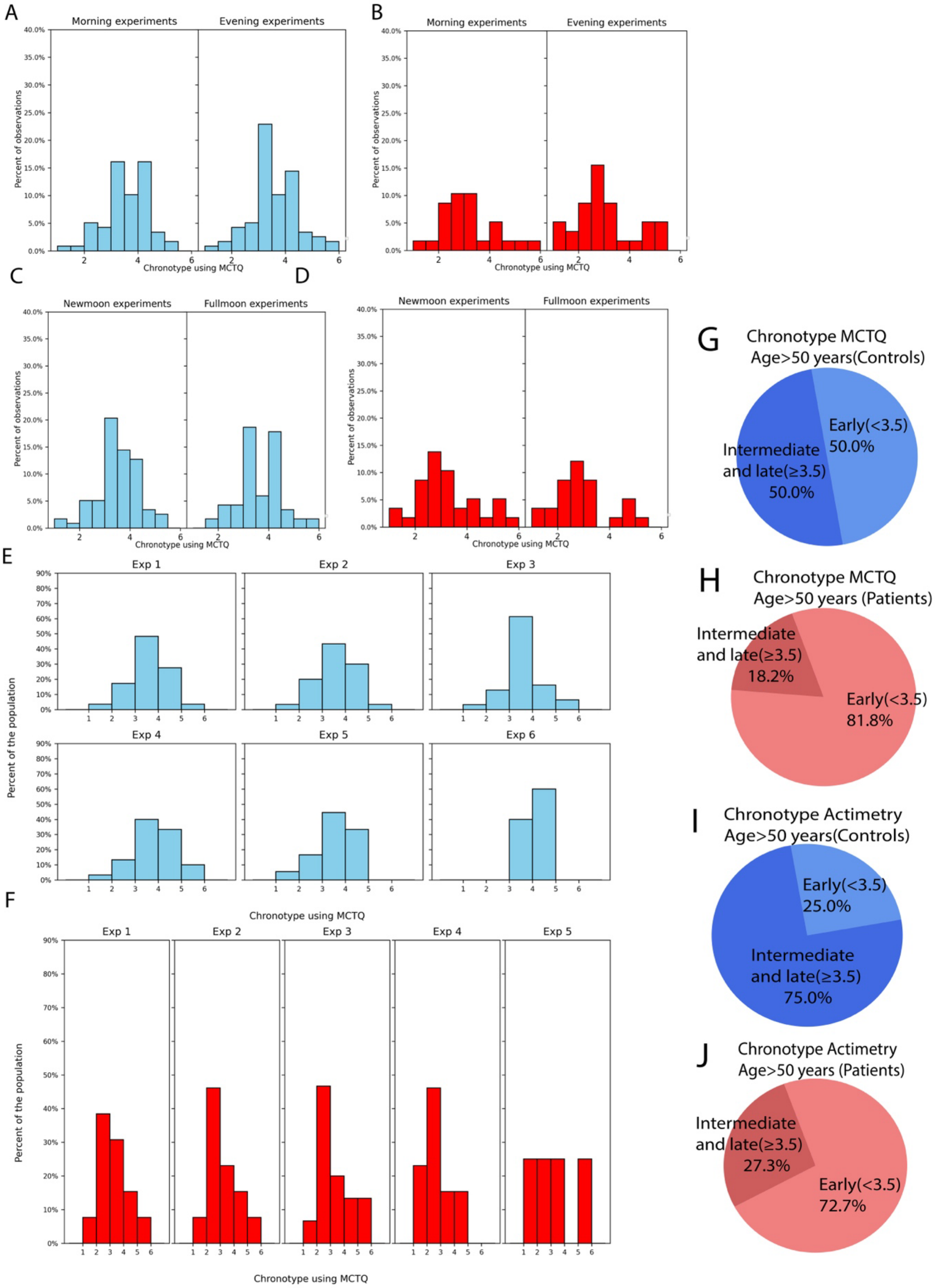


***Figure S1. Chronotype distribution:*** *Chronotype distribution shows no difference with respect to time of day of the online experiment:* ***A)*** *Histogram of chronotypes (MCTQ entries) of morning and evening experiments for the control population. (Kolmogorov-Smirnov test:* $D=0.07, p=0.996$*).* ***B)*** *Histogram of chronotypes (MCTQ entries) of morning and evening experiments for the patient population. (Kolmogorov-Smirnov test:* $D=0.18, p=0.74$*). Chronotype distribution shows no difference with respect to time of lunar month of the online experiment:* ***C)***

*Histogram of chronotypes (MCTQ entries) of new moon and full moon experiments for the control population. (Kolmogorov-Smirnov test: $D=0.13, p=0.54$).* ***D)*** *Histogram of chronotypes (MCTQ entries) of new moon and full moon experiments for the patient population. (Kolmogorov-Smirnov test: $D=0.18, p=0.77$). Chronotype distribution with respect to chronological order of the online experiment exhibits no differences:* ***E)*** *Histogram of chronotypes (MCTQ entries) of each consecutive experiment for the control population. (Kolmogorov-Smirnov test between session 1-2: $D=0.12, p=0.984$; session 2-3: $D=0.11, p=0.994$; session 3-4: $D=0.21, p=0.528$; session 4-5: $D=0.18, p=0.869$; session 5-6: $D=0.4, p=0.255$).* ***F)*** *Histogram of chronotypes (MCTQ entries) of each consecutive experiment for the patient population. (Kolmogorov-Smirnov test between session 1-2: $D=0.15, p=0.998$; session 2-3: $D=0.17, p=0.984$; session 3-4: $D=0.32, p=0.482$; session 4-5: $D=0.25, p=0.955$).* ***G, H)*** *Pie charts depicting the percent of early versus intermediate and late chronotypes as calculated using MCTQ, for individuals above 50 years old for, G: control and H: patients.* ***I, J)*** *Pie charts depicting the percent of early versus intermediate and late chronotypes based on actimetry readings for individuals above 50 years old for the I: control, J: patient group.*

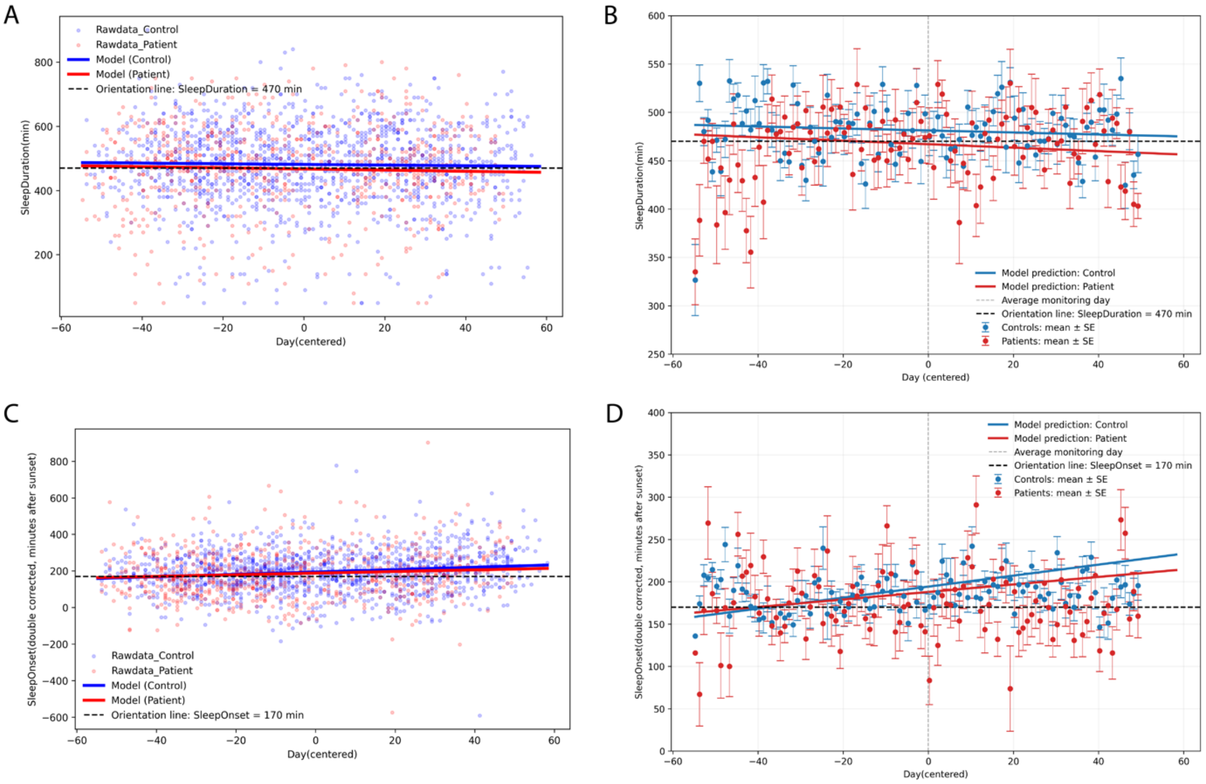


***Figure S2. Linear Mixed model analyses of sleep parameters: A)*** *Raw data and* ***B)*** *daily averaged data of maximum sleep duration for patients and controls plotted against centered day, along with regression lines from the linear mixed model analysis.* ***C)*** *Raw data and* ***D)*** *daily averaged data of sleep onset for patients and controls plotted against centered day, along with regression lines from the linear mixed model analysis. Day is centered so that Day_centered = 0 corresponded to the average monitoring day across observations.*

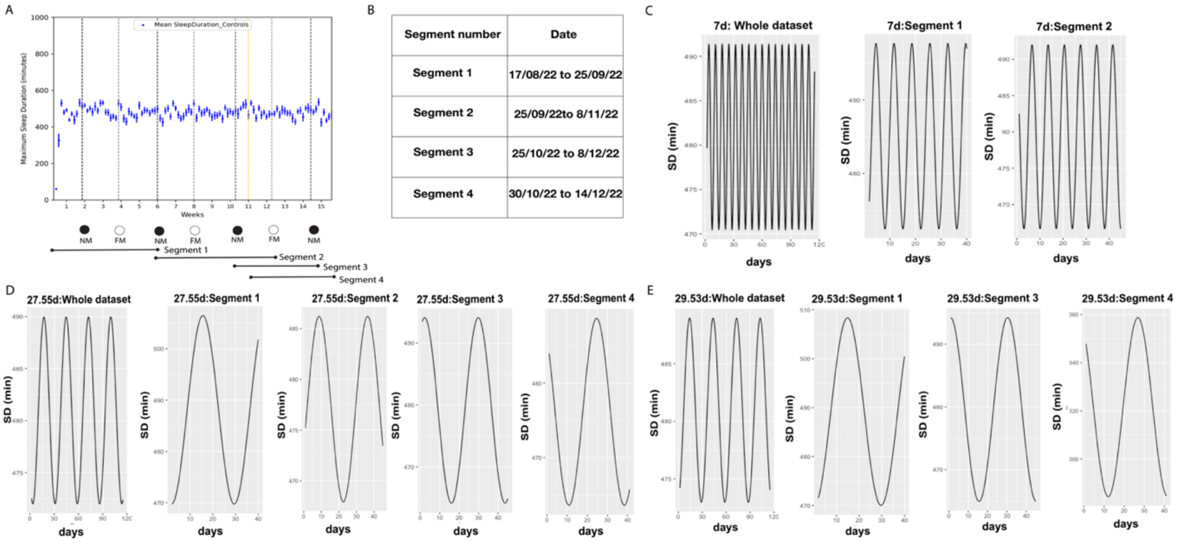


| Segment number | Date |
| --- | --- |
| Segment 1 | 17/08/22 to 25/09/22 |
| Segment 2 | 25/09/22to 8/11/22 |
| Segment 3 | 25/10/22 to 8/12/22 |
| Segment 4 | 30/10/22 to 14/12/22 |

***Figure S3. Insights on segmentation analyses and phase shifts: A)*** *Distribution of the average sleep duration for each day for the control population used here to portray segmentation of the time series.* ***B)*** *Division of segments with start and end dates.* ***C)*** *The best fitting cosine wave for the period of 7 days for the whole dataset, segment 1 and segment 2. D) The best fitting cosine wave for the period of 27.55 days for the whole dataset, segment 1, segment 2, segment 3 and segment 4.* ***E)*** *The best fitting cosine wave for the period of 29.53 days for the whole dataset, and segment 1, segment 3 and segment 4. See* ***SuppTable3*** *for acrophases and nearest calculated peaks (of the respective waves) close to the first day of the study and the start of each segment, for the best fitting sine waves for the respective 7, 27.55 and 29.53 day periods.*

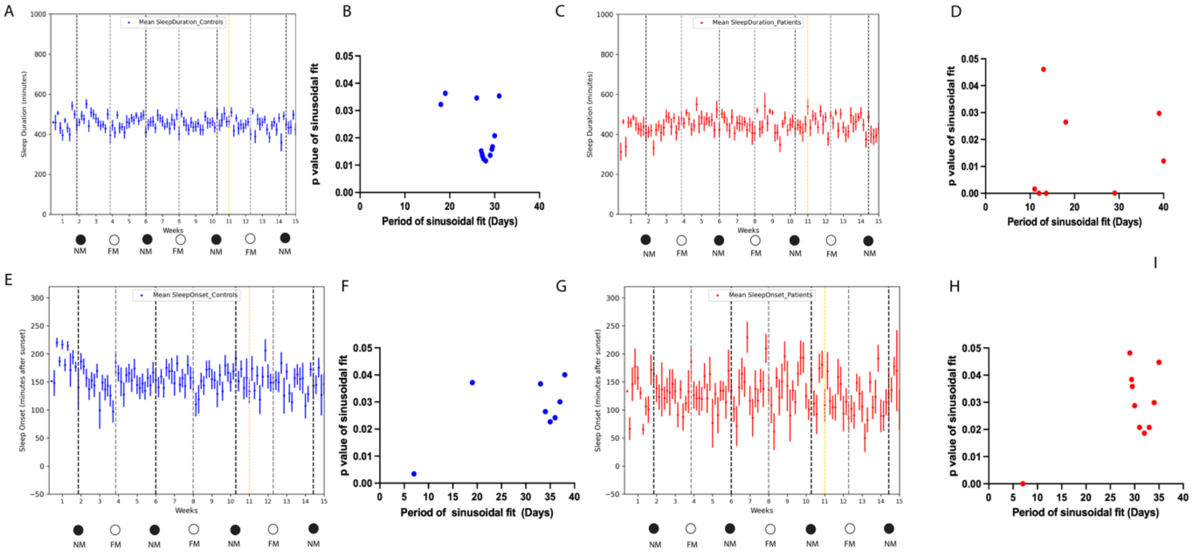


***Figure S4. Sleep parameter calculations done using sleep start times to filter major sleep episodes: A)*** *Distribution of the average sleep duration for each day for the control population and* ***C)*** *patient population plotted against moon phases.* ***B)*** *p- values of all significant cosine fits* ($p<0.05$) *for the daily major sleep episodes (maximum sleep duration) plotted against their periods for the control population and* ***D)*** *patient population.* ***E)*** *Distribution of average sleep onset of the respective major sleep episodes of each day for the control population and G) patient population plotted against moon phases.* ***F)*** *p- values of all significant cosine fits* ($p<0.05$) *for sleep onset plotted against their periods for the control population and* ***H)*** *patient population.*

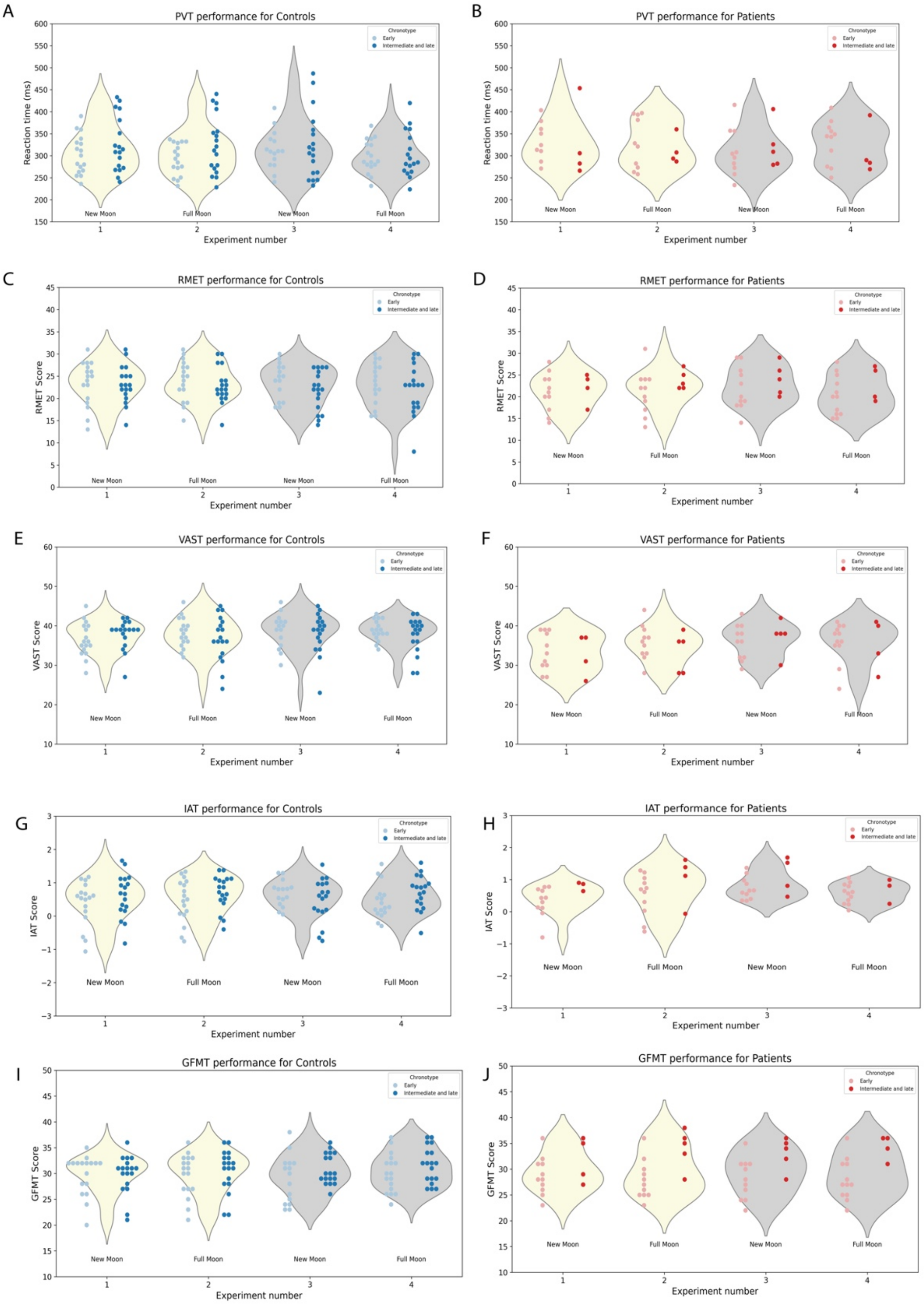


***Figure S5. Distribution of performance measures of all tasks for the control and patient group, showing the time of day and moonphase in which the experiment was conducted: A)*** *Distribution of reaction times for the PVT (Psychomotor Vigilance Task) for the control and* ***B)*** *patient group.* ***C)*** *Distribution of RMET (Reading the Mind in The Eyes Test) scores for the control and* ***D)*** *patient group.* ***E)*** *Distribution of VAST (Visual Aesthetic Sensitivity Test) scores for the control and* ***F)*** *patient group.* ***G)*** *Distribution of IAT (Implicit Association Test) D-scores for the control and* ***H)*** *patient group.* ***I)*** *Distribution of GFMT (Glasgow Face Matching Test) scores for the control and* ***J)*** *patient group. Yellow violin plots: experiments done in the morning hours, grey violin plots: evening experiments. The respective moon phases in which the experiments are done, and chronological order in*

*which the experiments are done are also marked. early chronotypes: lighter dot colour, intermediate and late chronotypes: darker dot colour.*

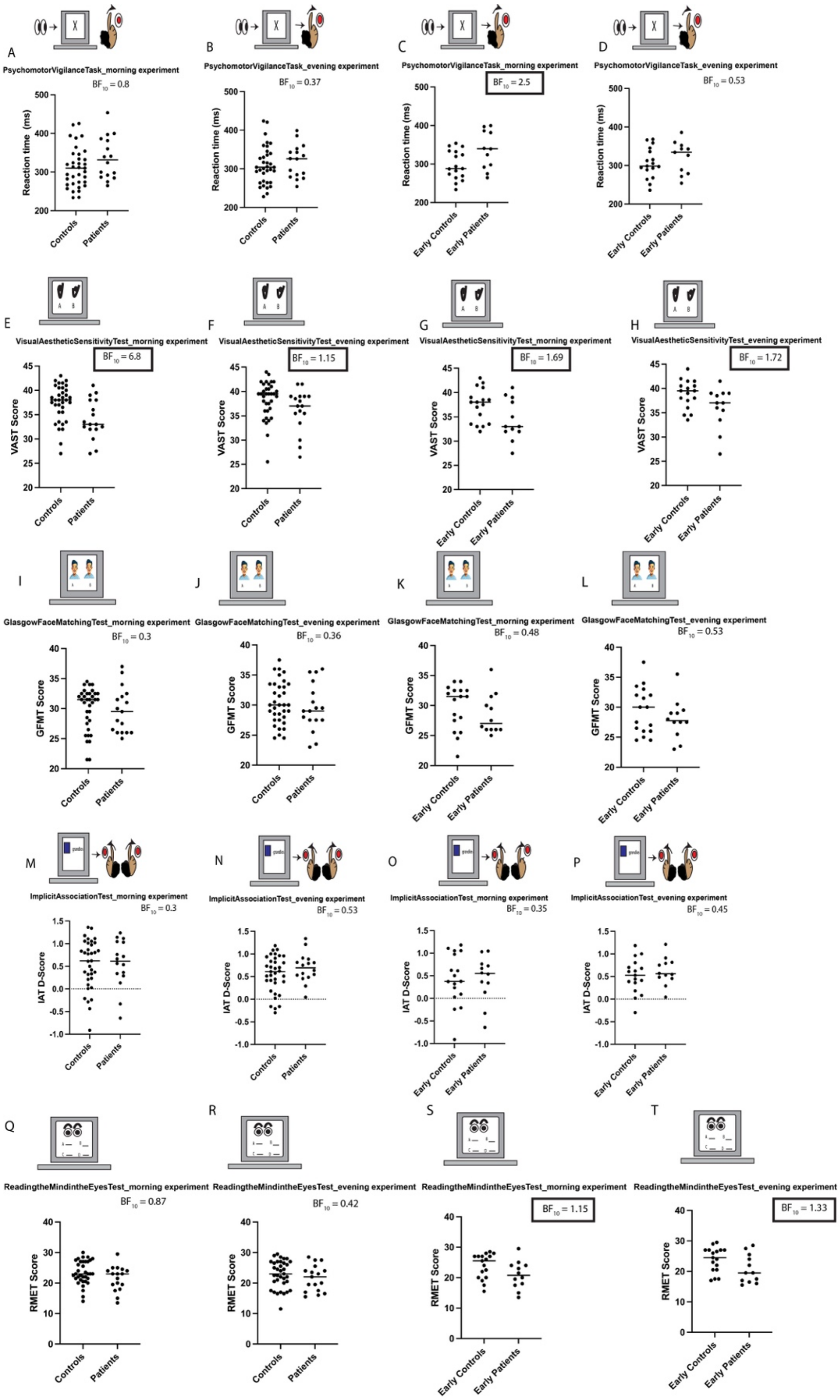


***Figure S6. The impact of time of day on the performance of patients vs. controls for all psychology-based tasks considered: A)*** *Patients were observed to have no significant difference in performance in comparison to the controls in the PVT (Psychomotor Vigilance Task) in the morning and* ***B)*** *evening experiments. However, moderate evidence of a meaningful difference is observed in the* ***C)*** *morning experiments where early chronotype patients*

*perform less well than the early chronotype controls, and not in the **D)** evening ones. **E)** The controls perform better than the patient population in the VAST (Visual Aesthetic Sensitivity Test) with strong evidence for a meaningful difference in the morning experiments, **F)** and weak evidence for the evening experiments. **G)** When early chronotypes in both cohorts are compared we observed weak evidence for meaningful statistical difference in performance in both morning and **H)** evening experiments. No significant difference in performance were observed between the controls and patients in the GFMT (Glasgow Face Matching Test) for the **I)** morning and **J)** evening experiments, and in comparisons made between the performances of their respective early chronotypes for the **K)** morning and **L)** evening experiments. The same observation is made for the IAT (Implicit Association Test), depicted in **M,N,O,P)**. For the RMET (Reading the Mind in The Eyes Test), patients were observed to have no significant difference in performance in comparison to the controls **Q)** in the morning and **R)** evening experiments. Weak evidence of a meaningful difference is observed in the **S)** morning and **T)** evening experiments, however, where early chronotype patients perform less well than the early chronotype controls. $BF_{10}$ in each plot refers to the Bayes Factor in favor of the alternative hypothesis (H1)over the null(H0).*

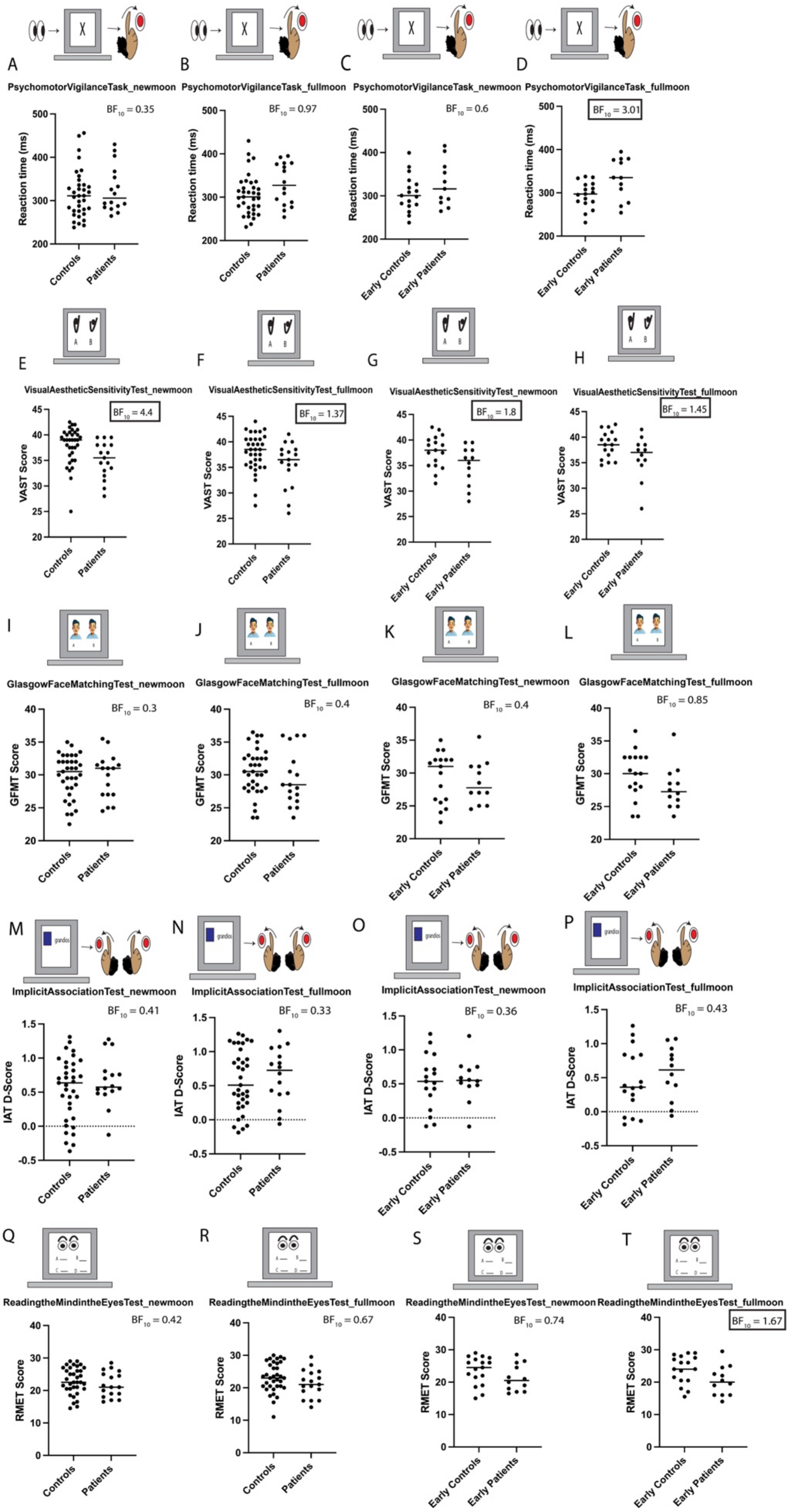


***Figure S7. The impact of time of lunar cycle/month on the performance of patients vs. controls for all psychology-based tasks considered: A)*** *The patients have no significant difference in performance in comparison to the controls in the PVT (Psychomotor Vigilance Task) in the new moon and* ***B)*** *full moon experiments. No significant difference in performance in this test was observed between cohorts when their respective early*

*chronotypes were considered in **C)** the new moon experiments, but **D)** substantial evidence for the patients performing less well than the controls was observed for full moon experiments. **E)** For the VAST (Visual Aesthetic Sensitivity Test), strong evidence for the controls performing better than the patients was observed for new moon experiments and **F)** weak evidence for the same was observed for full moon experiments. When performances of the respective early chronotypes in both cohorts are compared, weak evidences for significant difference in performance in this test was observed in both **G)** newmoon and **H)** fullmoon experiments. No significant difference in performance were observed between the controls and patients in the GFMT (Glasgow Face Matching Test) for the **I)** newmoon and **J)** fullmoon experiments, and in comparisons made between the performances of their respective early chronotypes for the **K)** new moon and **L)** full moon experiments. The same observation is made for the IAT (Implicit Association Test), depicted in **M, N, O, P**). For the RMET (Reading the Mind in The Eyes Test), no significant difference in performance was observed between the controls and patients for the **Q)** newmoon and **R)** fullmoon experiments. In comparisons made between the performances of their respective early chronotypes, no difference in performance measurements was observed for the **S)** new moon experiments while **T)** weak evidence for a difference was observed for the full moon experiments. $BF_{10}$ in each plot refers to the Bayes Factor in favor of the alternative hypothesis (H1)over the null(H0).*
